# Chaperone-mediated V-ATPase assembly regulates hemoglobin trafficking and processing in malaria parasites

**DOI:** 10.64898/2026.12.01.770150

**Authors:** Moumita Sengupta, Victor Alonso Meyer, Heidrun von Thien, Anna Bachmann, Tim-Wolf Gilberger, Katharina Scholz-Höhn, Joachim Michael Matz

## Abstract

During intraerythrocytic development, the malaria parasite *Plasmodium falciparum* endocytoses large quantities of hemoglobin for degradation in its digestive vacuole (DV), a process linked to antimalarial drug susceptibility. Vacuolar hemoglobin processing is essential for parasite survival and highly pH-dependent. The DV lumen is acidified by the V-ATPase, a proton pump comprising a cytosolic V_1_ sector and a membrane-embedded V_o_ sector. However, the mechanisms governing parasite V-ATPase assembly and regulation remain poorly understood. Here, we identify a highly divergent Rabconnectin-3-like protein (Rbcn3L) in *P. falciparum* and characterize its essential role in V-ATPase assembly and hemoglobin trafficking. Rbcn3L inactivation resulted in undegraded hemoglobin buildup in the DV and accumulation of hemoglobin transport compartments (HTCs) in the parasite cytoplasm, phenotypes recapitulated by V_1_ subunit knockout. Rbcn3L depletion selectively disrupted membrane association of V_1_, but not V_o_, subunits, resulting in elevated vacuolar pH and increased sensitivity to V-ATPase inhibitors. Nutrient deprivation induced V-ATPase sector dissociation, which was reversed by glucose in an Rbcn3L-dependent manner. HTCs accumulating in the absence of functional V-ATPase were dispersed throughout the parasite cytoplasm and failed to recruit Rab7, implicating the proton pump in endocytic trafficking upstream of the DV. Notably, V-ATPase was not observed on HTCs, which remained non-acidified, whereas a distinct V-ATPase pool was associated with the Golgi apparatus. Together, our findings identify Rbcn3L as a key V-ATPase assembly factor and reveal an unexpected role for the proton pump in early hemoglobin trafficking in malaria parasites. Our findings further demonstrate that V-ATPase-mediated endocytic maturation can be uncoupled from direct acidification of transport compartments.

## INTRODUCTION

*Plasmodium falciparum* is a unicellular eukaryotic parasite that causes malaria by infecting human red blood cells (RBCs). RBC invasion is initiated by an extracellular merozoite, which enters the host cell while establishing a surrounding membrane-bound compartment known as the parasitophorous vacuole (*1*). Within this niche, the parasite grows and multiplies, progressing through the ring, trophozoite, and schizont stages. The cycle concludes with rupture of the parasitophorous vacuole and the host cell membrane, releasing merozoites that propagate the infection to new RBCs (*2*).

Within the RBC, *P. falciparum* obtains amino acids by digesting up to 80% of the host cell’s hemoglobin (*3*). The RBC cytosol is internalized through cytostomes, which are prominent invaginations formed by the parasite’s plasma membrane and the parasitophorous vacuole membrane (*4, 5*). These invaginations give rise to double-membrane-bound hemoglobin transport compartments (HTCs), which are trafficked to an acidic lysosome-like organelle known as the digestive vacuole (DV), where hemoglobin is degraded (*3, 6, 7*). Whether HTCs are functionally analogous to classical endosomes and undergo a similar maturation process remains unclear. So far, the number of endosomal markers reported to localize to HTCs remains small, with the endocytic signature lipid PI3P and the small GTPase Rab5B among them (*6, 8*).

Upon reaching the DV, the outer membrane of the HTC fuses with the digestive vacuole membrane (DVM), presumably mediated by SNARE proteins, releasing a single-membrane-bound, hemoglobin-containing vesicle into the vacuolar lumen (*9–11*). The vesicle membrane is subsequently disrupted, allowing hemoglobin to undergo proteolytic degradation. The resulting peptides and amino acids are exported into the parasite cytosol for metabolic use (*12, 13*), while the released heme is sequestered into bioinert hemozoin crystals, thereby limiting heme-associated oxidative damage (*14, 15*). Hemoglobin consumption and heme biomineralization are essential for blood-stage survival (*16, 17*) and influence the parasite’s susceptibility to several antimalarial drugs. In particular, 4-aminoquinolines such as chloroquine and amodiaquine bind to free hematin and to the surface of hemozoin crystals, thereby inhibiting heme detoxification (*18, 19*). Heme released during hemoglobin breakdown also contributes to the antimalarial activity of the current frontline drug artemisinin by promoting cleavage of its endoperoxide bridge and generating reactive intermediates that kill the parasite (*20, 21*). Consequently, mutations that affect the parasite’s ability to ingest, traffic, or degrade hemoglobin can confer partial resistance to these antimalarials (*22–24*).

The DV maintains an acidic luminal pH of ∼5, which supports membrane lysis, globin proteolysis, and heme biomineralization (*7, 9, 25–27*). As in other terminal endocytic compartments, this acidic environment is established by the vacuolar-type H⁺-ATPase (V-ATPase), a multi-subunit pump that couples ATP hydrolysis to proton translocation (*9, 28*). Beyond its essential role in parasite physiology, the V-ATPase has recently attracted interest as a potential drug target, following the identification of mutations in its subunits in parasites resistant to novel antimalarial compounds (*29, 30*). Moreover, the proton gradient generated by the V-ATPase has been proposed to promote the accumulation of weak-base antimalarials in the DV through ion trapping, with additional mechanisms potentially contributing to drug partitioning (*9, 31*).

In eukaryotic cells, the V-ATPase drives the progressive acidification of compartments along the endocytic pathway, from early and late endosomes to lysosomes, which typically maintain the lowest luminal pH (*32*). These distinct pH environments contribute to compartment identity and regulate key cellular processes, including receptor-ligand dissociation, cargo sorting, and the activation of hydrolytic enzymes (*33*). The V-ATPase also establishes proton gradients across other membranes, including those of the Golgi apparatus, secretory vesicles and, in certain cell types, the plasma membrane. Through these diverse functions, the V-ATPase supports essential cellular processes, and its dysregulation has been implicated in various pathological conditions, including neurodegeneration, cancer, and infectious diseases (*34, 35*).

The V-ATPase consists of two multi-subunit sectors: the cytosolic V_1_ sector, which hydrolyzes ATP, and the membrane-embedded V_o_ sector, which translocates protons (*34*) (Figure 1A). The V_1_ sector contains a catalytic hexamer composed of three V_1_A and three V_1_B subunits. ATP hydrolysis by this hexamer drives rotation of the central stalk, formed by subunits V_1_D and V_1_F, which transmits torque to the V_o_ sector via subunit V_o_d (*36, 37*). The catalytic hexamer is stabilized by three peripheral stalks, each composed of V_1_E and V_1_G subunits, which prevent the catalytic sector from rotating (*36*). The V_o_ sector contains a ring of proteolipid subunits, comprising different isoforms: V_o_c, V_o_c’, and V_o_c’’. Rotation of this ring, in coordination with subunit V_o_a, couples proton binding and release on opposite sides of the membrane, thereby driving proton translocation (*36, 37*).

**Figure 1.**
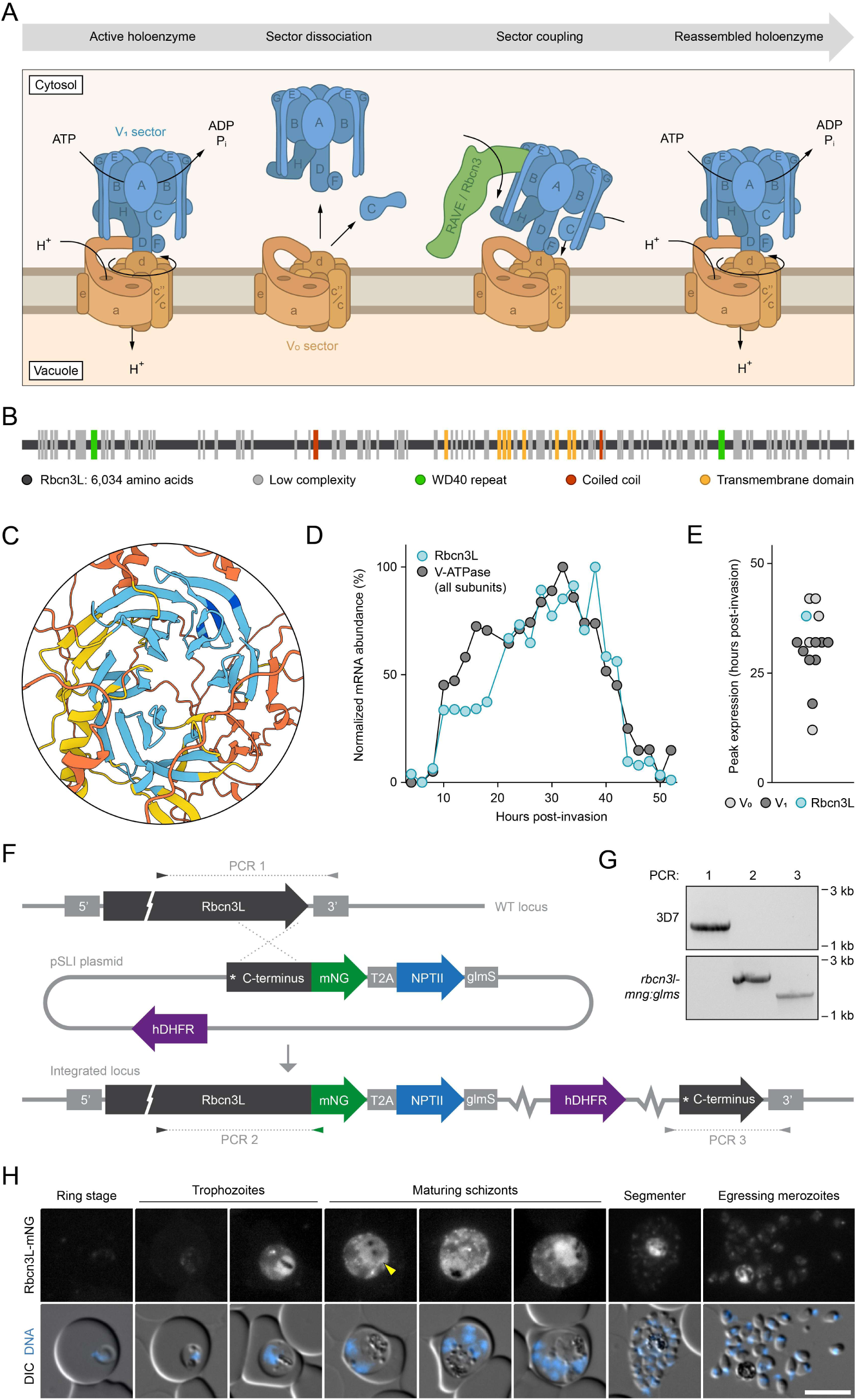
*Plasmodium falciparum* expresses a large, unstructured protein with distant similarity to Rabconnectin-3. **(A)** Schematic representation of reversible V-ATPase assembly in eukaryotes, illustrating dissociation of the V_1_ (blue) and V_o_ (orange) sectors and their subsequent reassembly, facilitated by RAVE/Rabconnectin-3 complexes (green). V-ATPase subunits are labelled with single letters for simplicity. **(B)** Domain architecture of Rabconnectin-3-like protein (Rbcn3L, PF3D7_0804500). **(C)** AlphaFold3 modelling of the C-terminal 1,200 amino acids of Rbcn3L predicts a β-propeller fold. The model is colored according to the predicted Local Distance Difference Test (pLDDT) scores: dark blue, >90; light blue, 70-90; yellow, 50-70; and orange, <50. **(D,E)** Rbcn3L and V-ATPase subunits exhibit similar transcriptional profiles throughout the intraerythrocytic cycle (D), with transcript abundance peaking during the developing schizont stage (E) (*57*). Expression levels were normalized to the minimum and maximum transcript abundance across the intraerythrocytic cycle. For V-ATPase, transcript abundance represents the combined expression profile of all subunits. **(F)** Genetic strategy for endogenous tagging of Rbcn3L with mNeonGreen (mNG) and inducible *glmS*-mediated knockdown. The wild-type (WT) locus, pSLI targeting plasmid and modified locus are shown, together with the primer combinations used for diagnostic PCR. **(G)** Diagnostic PCRs confirm integration of the targeting construct at the Rbcn3L locus and the absence of detectable contaminating WT 3D7 parasites, using the primer combinations shown in (F). **(H)** Expression and subcellular localization of mNG-tagged Rbcn3L. Fluorescence signal is generally low but most prominent in developing schizonts, where it exhibits a diffuse, punctate distribution. Rbcn3L signal is also frequently detected at the digestive vacuole membrane (yellow arrowhead). Porphyrin-mediated autofluorescence is visible in the vacuolar lumen. Scale bar, 5 µm. ATP, adenosine triphosphate; ADP, adenosine diphosphate; P_i_, inorganic phosphate; H^+^, proton; RAVE, regulator of the H^+^-ATPase of vacuoles and endosomes; T2A, skip peptide; NPTII, neomycin phosphotransferase II; *glmS*, glucosamine-responsive self-cleaving ribozyme; hDHFR, human dihydrofolate reductase; DIC, differential interference contrast; DNA, Hoechst 33342.

While the V_1_ sector subunits assemble directly in the cytosol (*38, 39*), the subunits of the V_o_ sector are first inserted into the ER membrane, where they are organized with the help of dedicated assembly factors and chaperones before being exported to the Golgi apparatus for further trafficking (*40, 41*). The V_1_ and V_o_ sectors are thus assembled separately, with their subsequent coupling representing the last step in the formation of the functional V-ATPase holoenzyme. This final linkage provides an important mechanism for regulating V-ATPase activity, allowing proton pumping to be adjusted in response to cellular conditions. Certain stress signals, particularly the depletion of glycolytic carbon sources, can induce the dissociation of V_1_ from V_o_ (*42, 43*) (Figure 1A). This dissociation is accompanied by structural rearrangements in both sectors that prevent ATP hydrolysis and proton translocation (*44, 45*). Upon restoration of favorable conditions, these changes are reversed, allowing the two sectors to re-associate and re-establish proton-pumping activity.

In yeast, V-ATPase reassembly is facilitated by RAVE (regulator of the ATPase of vacuoles and endosomes), a three-protein chaperone complex comprising Rav1, Rav2, and Skp1 (*46*) (Figure 1A). RAVE localization is glucose-dependent: the complex associates with the vacuolar membrane when glucose is available and redistributes to the cytosol upon glucose depletion (*47*). A recent cryo-EM study of RAVE bound to a partially intact V_1_ sector from glucose-deprived yeast cells revealed direct contact between Rav1 and V_1_, although the interaction interface was surprisingly small (*48*). No major conformational differences were observed compared with the dissociated V_1_ sector alone, suggesting that additional interactions and structural rearrangements might occur during subsequent stages of reassembly (*48*). Interestingly, RAVE also appears to contribute to the biosynthetic assembly of the V-ATPase, as its inactivation causes sector dissociation even in a mutant engineered to prevent regulated disassembly (*49*).

In metazoans, the Rabconnectin-3 complex is the functional counterpart of RAVE and comprises Rabconnectin-3α, Rabconnectin-3β, and ROGDI (*46*). Although experimental structures are not yet available, both Rabconnectin-3α and Rabconnectin-3β share similarities with Rav1. These include a C-terminal region rich in α-helices, which forms an α-solenoid in Rav1, and an N-terminal region rich in WD40 repeats, which form two perpendicular seven-bladed β-propellers in Rav1 (*46*). The Rabconnectin-3 proteins appear to contain additional WD40 repeats at their C-termini, which are predicted to form a further β-propeller (*46*). ROGDI is considered the functional counterpart of Rav2, whereas evidence for the involvement of Skp1 in Rabconnectin-3 complexes remains limited (*46, 50*).

Although it remains unknown whether the *Plasmodium* V-ATPase undergoes similar regulatory dynamics, its integrity is essential for parasite survival during the blood stage (*9, 51*). Genetic inactivation of its catalytic hexamer subunits triggers widespread disassembly of the V_1_ sector and arrests parasite development (*9, 51*). The resulting loss of proton pumping deacidifies the DV and impairs lysis of the inner HTC membrane in the vacuolar matrix, thereby preventing hemoglobin from being released for degradation (*9, 51*). Increased DV autofluorescence further indicates the accumulation of heme-derived porphyrins, suggesting that pH dysregulation also disrupts the sequestration of free heme into hemozoin crystals (*9*). Beyond proton translocation, the V_o_ sector of the *Plasmodium* V-ATPase appears to play an additional non-catalytic role in balancing fusion and fission at the DVM, as its inactivation leads to vacuolar membrane fragmentation and HTC accumulation (*9, 52*).

Unlike free-living yeast, which encounter fluctuating environmental conditions that necessitate reversible V-ATPase disassembly, *P. falciparum* blood-stage parasites reside in a relatively stable, buffered environment with a consistent nutrient supply. It therefore remains unclear whether malaria parasites also undergo reversible V-ATPase disassembly and, if so, how this process is regulated. Here, we identify and functionally characterize a divergent, highly disordered Rabconnectin-3-related protein in *P. falciparum* and demonstrate that it is essential for parasite survival, V-ATPase function, and the glucose-responsive association of the two V-ATPase sectors. Furthermore, we uncover a previously unrecognized role for the V-ATPase holoenzyme in early endosomal maturation, which, surprisingly, appear to be independent of HTC acidification.

## RESULTS

### *P. falciparum* encodes a large disordered protein with distant similarity to Rabconnectin-3

To investigate the molecular basis of V-ATPase regulation in *P. falciparum*, we searched the parasite genome for proteins related to the RAVE/Rabconnectin-3 machinery, but found no clear orthologs apart from Skp1 (PF3D7_1367000), which functions as a versatile adapter in various protein assemblies (*53, 54*). However, sequence-based annotation using the PANTHER classification system suggested a possible association of the highly disordered parasite protein PF3D7_0804500 with the Rabconnectin-related protein family (*55*). This tentative assignment, however, is not readily supported by direct sequence comparison, which revealed no obvious evidence of characteristic structural features, such as the β-propeller domains and α-solenoid region found in Rabconnectins (*46*). Instead, PF3D7_0804500 is dominated by low-complexity regions and internal repeat arrays, including asparagine-rich, histidine-rich, and acidic tyrosine-rich motifs, interspersed with potentially folded domains and hydrophobic segments (Figure 1B).

At 6,034 amino acids, the protein is approximately twice the size of Rabconnectin-3α orthologs in other model organisms. Eight transmembrane domains and two coiled-coil regions are predicted toward the center of the protein. In addition, a single WD40 repeat is predicted near each terminus (Figure 1B). AlphaFold3 modelling provided little interpretable structural information for most of PF3D7_0804500 (*56*). Notably, however, the region surrounding the C-terminal WD40 repeat was predicted with reasonable confidence to adopt a seven-bladed β-propeller fold, consistent with a potential affiliation with the Rabconnectin family (Figure 1C). Based on this tentative association, we refer to PF3D7_0804500 hereafter as Rabconnectin-3-like protein (Rbcn3L).

### Rbcn3L is expressed during asexual blood-stage development

To assess the temporal expression of Rbcn3L during asexual blood-stage development, we examined its transcript abundance across the intraerythrocytic cycle, as reported in a previously published RNA sequencing dataset (*57*). Expression broadly mirrored that of the V-ATPase, peaking during the transition from late trophozoites to developing schizonts, approximately 28-38 hours post-invasion (Figure 1D,E).

We next generated a transgenic *P. falciparum* line in which the endogenous Rbcn3L locus was C-terminally tagged with mNeonGreen (mNG) using the selection-linked integration (SLI) system (*58*) (Figure 1F). A *glmS* ribozyme sequence was appended downstream of the tag to enable glucosamine-inducible mRNA destabilization. Correct genomic integration of the construct and absence of residual wild-type parasites were confirmed by diagnostic PCR (Figure 1G).

Live-cell microscopy of the *rbcn3l-mng:glms* mutant revealed weak but detectable mNG fluorescence throughout asexual blood-stage development, with the strongest signal in developing schizonts (Figure 1H). Fluorescence was diffusely distributed throughout the parasite, with frequent punctate or patch-like foci that were sometimes observed near the DV, although this association was not consistent. Because the protein was expressed at low levels, long exposure times were required, resulting in prominent DV-associated autofluorescence that was unlikely to represent genuine mNG signal. The low expression of Rbcn3L is consistent with observations in yeast, where the RAVE complex has been reported to be approximately tenfold less abundant than the V-ATPase (*46, 59*).

### Endogenous tagging and partial knockdown of Rbcn3L impair parasite viability

To assess the effects of Rbcn3L knockdown on parasite fitness, synchronized *rbcn3l-mng:glms* ring-stage cultures were supplemented with 2.5 mM glucosamine to induce mRNA destabilization. Quantitative fluorescence microscopy revealed only a modest reduction in Rbcn3L-mNG levels, which decreased to ∼78% of those in phosphate-buffered saline (PBS)-treated controls (Supplementary Figure S1A). Using flow cytometry-assisted determination of parasitemia, we monitored proliferation of the *rbcn3l-mng:glms* parasites alongside parental 3D7 controls, each cultured in the presence or absence of glucosamine. While 3D7 parasites replicated efficiently over multiple cycles both in the presence and absence of glucosamine, *rbcn3l-mng:glms* parasite proliferation was significantly reduced even in the absence of the inducer, suggesting that the mNG tag already compromises Rbcn3L function (Supplementary Figure S1B). Glucosamine-induced knockdown further impaired parasite proliferation, although growth was not completely abolished.

### Rbcn3L is essential for blood-stage survival

Given the limited knockdown achieved with the *glmS* ribozyme, we employed an alternative genetic strategy to enable conditional deletion of Rbcn3L using the DiCre system (*60*). Two sequential rounds of CRISPR/Cas9-mediated genome editing were performed to introduce two *LoxP* sites into the Rbcn3L locus: one within an artificial intron near the N-terminus and the other immediately downstream of the stop codon (Figure 2A). In light of the functional interference observed with the C-terminal mNG fusion, no tag was introduced into the coding sequence. Correct integration of both targeting constructs into the genome of DiCre-expressing B11 parasites (*61*) was confirmed by diagnostic PCR. The results verified double homologous recombination at both the 5′ and 3′ integration sites, as well as the expected size shifts associated with insertion of the *LoxP* sites and the artificial intron (Figure 2B).

**Figure 2.**
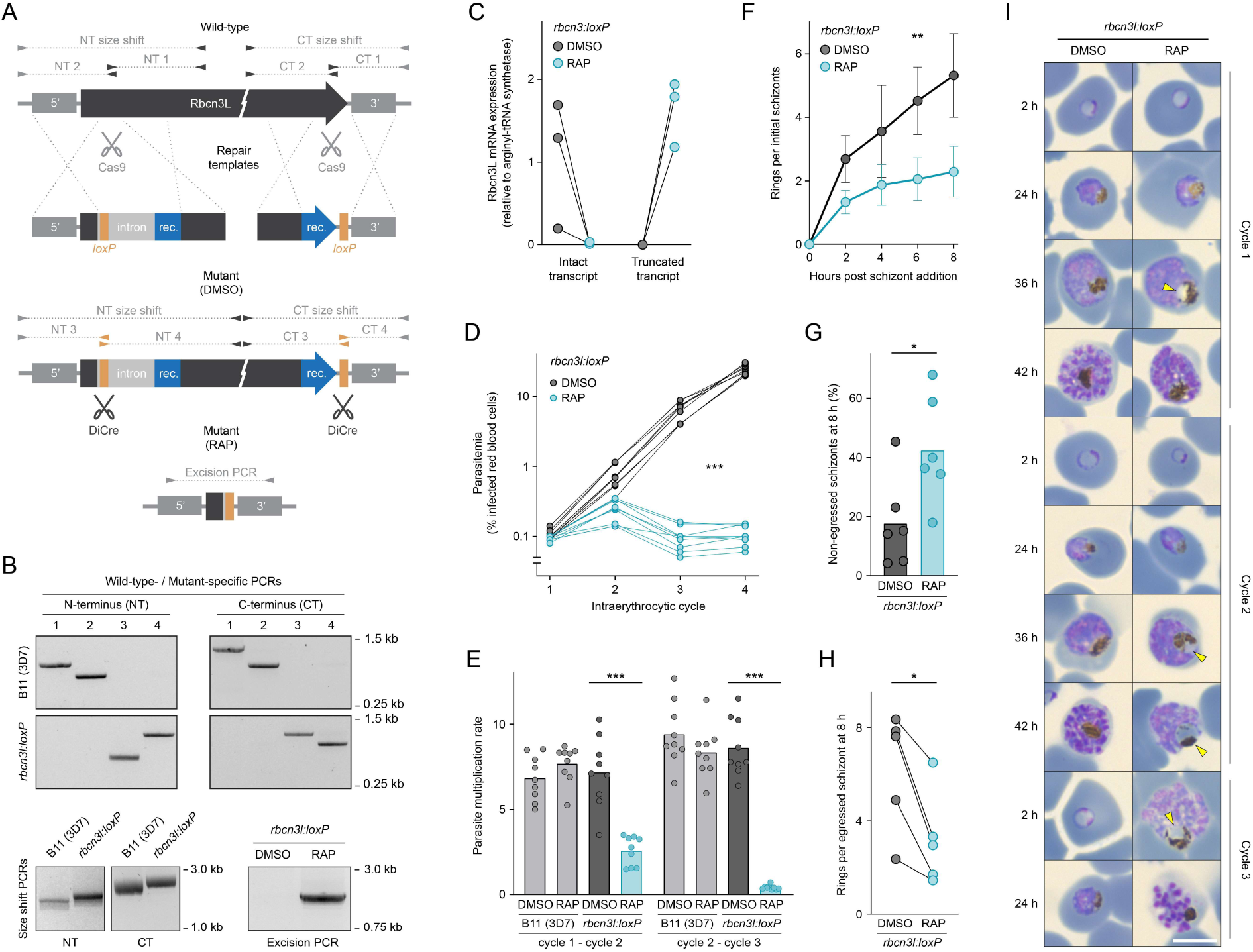
Rbcn3L is essential during schizont maturation. **(A)** Genetic strategy for rapamycin (RAP)-inducible deletion of Rbcn3L using the dimerizable Cre recombinase (DiCre) system. Two sequential rounds of Cas9-mediated genome editing introduced loxP sites flanking 99% of the coding sequence, one within an intron near the start codon and the other immediately downstream of the stop codon. Shown are the original locus in DiCre-expressing B11 recipient parasites (*61*), the two repair templates used for double homologous recombination, and the resulting *rbcn3l:loxP* mutant before and after DiCre-mediated excision. Recodonized (rec.) sequences are shown in blue, and primer combinations used for diagnostic PCR are indicated. **(B)** Diagnostic PCRs confirm integration of the repair templates and the absence of detectable contaminating B11 parasites (top), as well as the expected size shifts following *loxP*-site integration (bottom left) and RAP-induced excision (bottom right). Primer combinations are indicated in (A). **(C)** Quantitative real-time PCR shows efficient depletion of Rbcn3L mRNA 44 hours after RAP treatment was initiated at the ring stage. Dimethyl sulfoxide (DMSO)-treated parasites served as the non-induced control. Intact Rbcn3L mRNA and the truncated transcript generated by excision were quantified relative to arginyl-tRNA synthetase mRNA. Individual values are shown. N = 3 biological replicates. Note that in two replicates, the intact transcript remained below the detection limit in RAP-treated parasites. **(D,E)** Rbcn3L deletion impairs cycle progression and ultimately leads to developmental arrest. Shown are population growth curves over four cycles (D) and parasite multiplication rates between cycles 1 and 2 and cycles 2 and 3 (E). DMSO- and RAP-treated B11 parasites are included as additional controls. Individual and mean values are shown. ***, *p* < 0.001; two-way ANOVA (D) and two-sided paired *t*-test (E). N = 3 biological replicates, each with 3 technical replicates. **(F-H)** Rbcn3L inactivation impairs schizont health and productive output during the first cycle. DMSO- and RAP-treated *rbcn3l:loxP* schizonts were isolated at the end of the first cycle and added to fresh red blood cells. Ring-stage and schizont populations were monitored by flow cytometry. (F) Rbcn3L-deficient schizonts produce fewer ring stages. The proportion of newly formed ring stages relative to the initial schizont population over time is shown as mean ± SEM. (G) Rbcn3L-deficient schizonts egress less efficiently. Shown is the proportion of schizonts remaining 8 hours after transfer, relative to the initial population. (H) Merozoites released from Rbcn3L-deficient schizonts exhibit reduced invasion efficiency. Shown is the number of rings generated per ruptured schizont 8 hours after transfer. Individual and mean values are shown. *, *p* < 0.05; **, *p* < 0.01; two-way ANOVA (F) and two-sided paired *t*-test (G,H). N = 6 (F,G) or 5 (H) biological replicates. **(I)** Rbcn3L-deficient parasites exhibit morphological abnormalities and fail to progress beyond the schizont stage in the second cycle. Shown are Giemsa-stained blood smears of DMSO- and RAP-treated *rbcn3l:loxP* parasites across three developmental cycles. Yellow arrowheads indicate vacuolar swelling. Scale bar, 5 µm.

The resulting *rbcn3l:loxP* parasite line was then treated with DMSO as control or with 20 nM rapamycin (RAP) to trigger DiCre-mediated excision of the Rbcn3L coding sequence, leaving only 70 of the 6,034 amino acids intact (Figure 2A). Diagnostic PCR confirmed efficient excision of the *LoxP*-flanked region, with no evidence of spontaneous recombination in DMSO-treated controls (Figure 2B). Quantitative real-time PCR showed that RAP treatment reduced the abundance of intact Rbcn3L mRNA by 98% within 44 hours of induction (Figure 2C). In contrast, the truncated transcript predicted to arise from Rbcn3L excision was readily detected in RAP-treated parasites but was nearly undetectable in DMSO-treated controls (Figure 2C). Together, these results confirmed efficient conditional deletion of Rbcn3L and depletion of its transcript.

To assess the impact of Rbcn3L deletion on parasite survival, we monitored replication of *rbcn3l:loxP* parasites over multiple cycles. While DMSO-treated controls replicated efficiently, RAP treatment reduced the number of parasites emerging in the second cycle by 2.8-fold (Figure 2D,E). Although a fraction of RAP-treated parasites entered the second cycle, they ultimately failed to complete it and showed no further replication (Figure 2D,E). In contrast, parental B11 parasites were unaffected by RAP treatment and displayed growth comparable to non-induced *rbcn3l:loxP* controls (Figure 2E).

To investigate why fewer Rbcn3L-null parasites were observed in the second cycle, we isolated schizonts from DMSO- and RAP-treated *rbcn3l:loxP* cultures at the end of the first cycle and added them to fresh RBCs. Parasite egress and invasion were monitored by flow cytometry, tracking schizont and ring-stage populations over time. Compared with DMSO-treated controls, RAP-treated cultures yielded fewer ring-stage parasites, while a greater number of non-egressed schizonts persisted (Figure 2F,G). Notably, schizonts that did egress also gave rise to fewer ring-stage parasites, suggesting that Rbcn3L deletion broadly compromises schizont fitness (Figure 2H). Together with the complete developmental arrest of RAP-treated parasites in the second cycle, these findings demonstrate that Rbcn3L is essential for parasite replication and asexual blood-stage development in *P. falciparum*.

### Inactivation of Rbcn3L causes intravacuolar hemoglobin accumulation

To determine the developmental stage at which Rbcn3L-deficient parasites arrest, we examined Giemsa-stained blood smears from synchronized *rbcn3l:loxP* cultures. RAP-treated parasites consistently arrested at the multinucleated schizont stage during the second cycle, prior to merozoite segmentation (Figure 2I). Strikingly, their DVs appeared larger than those of DMSO-treated controls in both the first and second cycle. These enlarged DVs exhibited a coloration similar to that of the RBC cytosol, consistent with the accumulation of undigested hemoglobin (Figure 2I). Quantitative microscopy confirmed the vacuolar size increase, with DV areas in RAP-treated parasites reaching 138% and 162% of those in DMSO-treated controls at 36 hours post-invasion in the first and second cycle, respectively (Figure 3A,B). At these timepoints, overall parasite size remained comparable between the two conditions, indicating that DV enlargement preceded detectable differences in parasite development (Figure 3C,D). We found that the *rbcn3l-mng:glms* parasite line also displayed vacuolar swelling, which was already evident under non-induced conditions and was further enhanced upon glucosamine-induced knockdown (Supplementary Figure S2).

**Figure 3.**
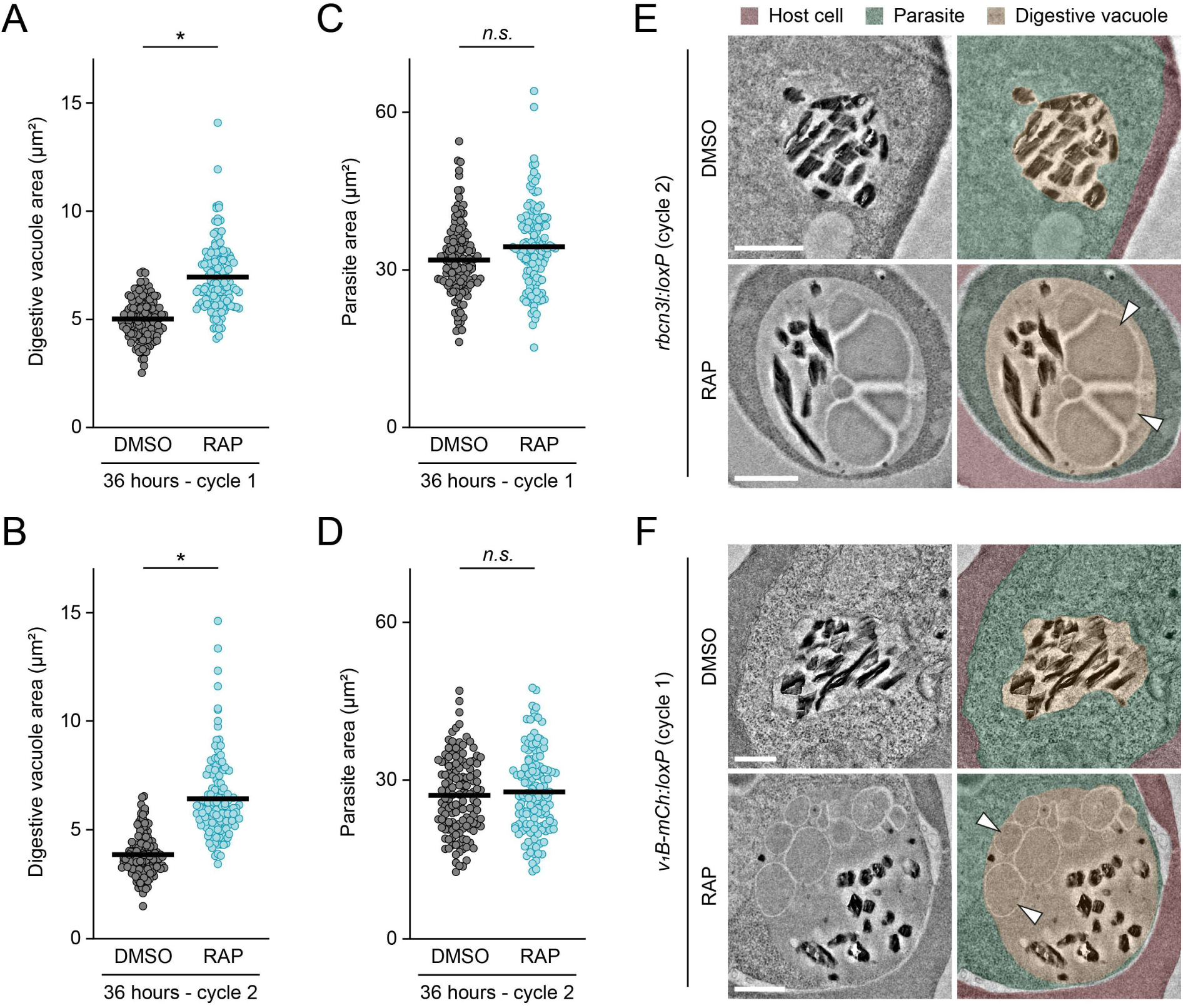
Rbcn3L inactivation blocks intravacuolar membrane lysis. **(A-D)** Rbcn3L deletion causes digestive vacuole swelling during schizont development in the first (A) and second (B) cycle after induction. Parasites were imaged live 36 hours post-invasion, and vacuole area was quantified. Parasite size remained unchanged at both time points (C,D). Individual and mean values are shown. *n.s.*, *p* > 0.05; *, *p* < 0.05; two-sided paired *t*-test. N = 132 parasites from 4 biological replicates. **(E,F)** Loss of either Rbcn3L or V_1_B impairs access to intravacuolar hemoglobin. Shown are transmission electron microscopy images of digestive vacuoles from *rbcn3l:loxP* (E) and *v_1_B:loxP* (F) parasites (*9*) treated with dimethyl sulfoxide (DMSO) or rapamycin (RAP). Right-hand panels are pseudo-colorized for clarity. White arrowheads indicate intravacuolar hemoglobin-containing vesicles. Scale bars, 0.5 µm.

Notably, the hemozoin crystals were not evenly distributed throughout the swollen DV of Rbcn3L-deficient parasites, but instead appeared displaced toward the DV periphery, a phenotype previously observed upon disruption of V_1_ sector integrity (*9*) (Figure 2I). We therefore examined DV ultrastructure in DMSO- and RAP-treated *rbcn3l:loxP* parasites by transmission electron microscopy and compared these to a conditional knockout of V-ATPase subunit V_1_B, hereafter referred to as *v_1_B:loxP* (*9*). DMSO-treated control parasites exhibited normal DV morphology, with hemozoin crystals distributed throughout the vacuolar matrix. In contrast, *Rbcn3L*-deficient parasites displayed markedly enlarged DVs containing electron-dense vesicular structures that displaced hemozoin crystals toward the DVM (Figure 3E). This phenotype was recapitulated in RAP-treated *v_1_B:loxP* parasites, in which impaired pH homeostasis compromises the lysis of hemoglobin-containing vesicles within the DV, as previously described (*9, 51*) (Figure 3F). This striking phenocopy suggests that Rbcn3L may contribute to the maintenance of vacuolar pH homeostasis.

### Rbcn3L inactivation increases vacuolar pH

To determine whether Rbcn3L inactivation increases DV pH, we generated *rbcn3l:loxP* parasites expressing a genetically encoded ratiometric pH biosensor, endogenously fused to the DV-localized protease plasmepsin 2. This biosensor comprises the pH-insensitive red fluorescent protein mCherry (mCh) and the green fluorescent protein superecliptic pHluorin (SEP), whose fluorescence is quenched under acidic conditions (*62*). In control parasites, mCh fluorescence was readily apparent within the DV, whereas the SEP signal was barely detectable (Figure 4A). Treatment with the V-ATPase inhibitor concanamycin A induced a strong SEP signal within the DV, confirming the responsiveness of the sensor to vacuolar deacidification. We then quantified the ratio of SEP to mCh fluorescence by live-cell imaging as a proxy of DV pH. Compared with DMSO-treated controls, this ratio increased 1.7-fold in RAP-treated parasites during the first cycle and 2.8-fold in the second cycle, indicating progressive DV deacidification following Rbcn3L inactivation (Figure 4B,C).

**Figure 4.**
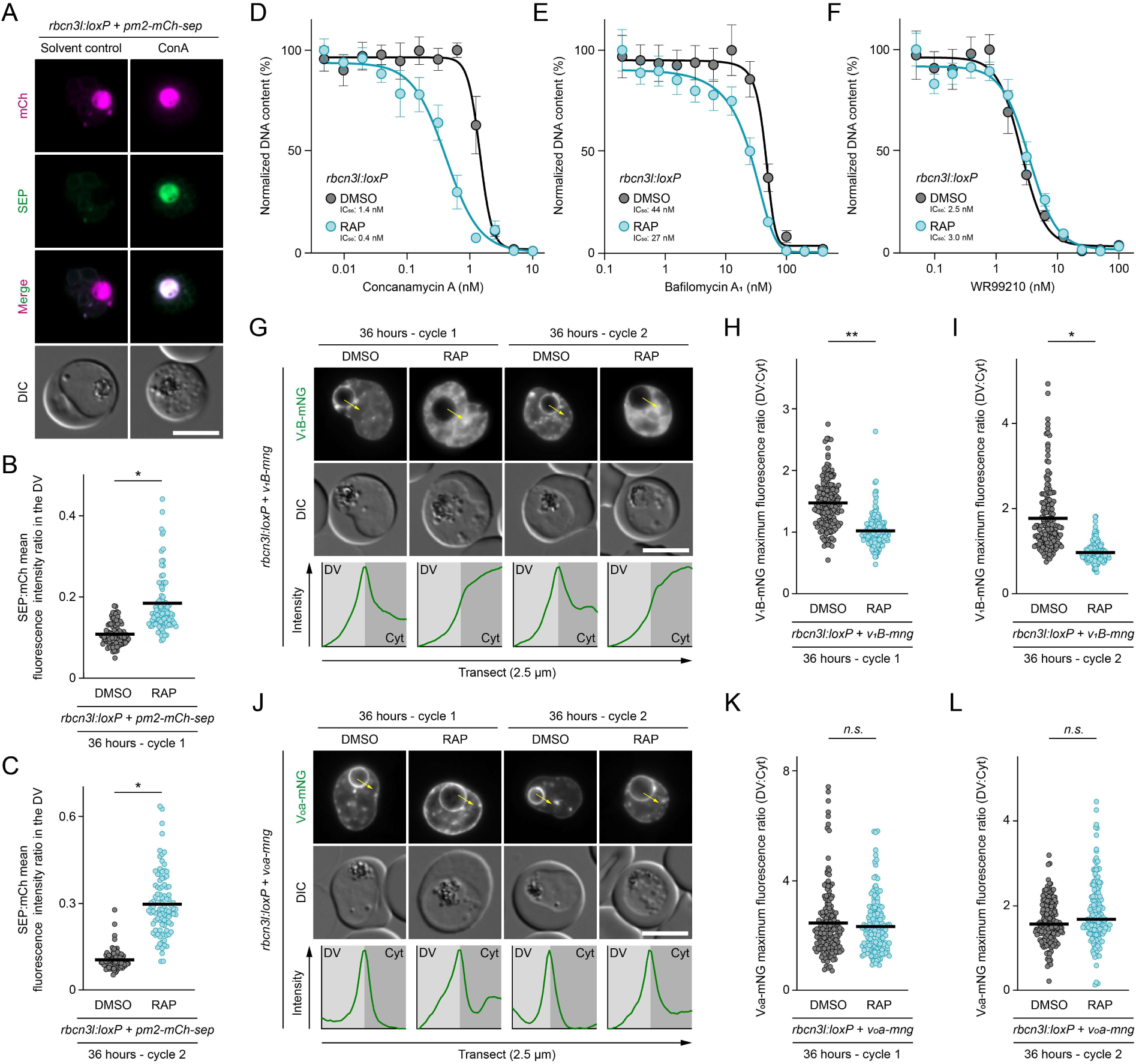
Rbcn3L is critical for vacuolar acidification and V-ATPase integrity. **(A)** Validation of the ratiometric pH biosensor PM2-mCh-SEP. Inhibition of V-ATPase by concanamycin A (ConA) increases superecliptic pHluorin (SEP) fluorescence. **(B,C)** Rbcn3L-deficient parasites exhibit increased vacuolar pH in the first (B) and second (C) cycle post-induction, as indicated by an increased SEP:mCh fluorescence ratio. Individual and mean values are shown. *, *p* < 0.05; two-sided paired *t*-test. N = 99 parasites from 3 biological replicates. **(D-F)** Rbcn3L-deficient parasites show increased sensitivity to the V-ATPase inhibitors ConA (D) and bafilomycin A_1_ (E), but not to the antifolate WR99210 (F). Parasite DNA content was quantified in the second cycle using SYBR Gold. Values were normalized to the highest (100%) and lowest (0%) readings. Data are shown as mean ± SEM. N = 3-5 biological replicates with three technical replicates each. IC_50_ values are indicated. **(G-I)** Rbcn3L inactivation reduces the association of V-ATPase subunit V_1_B with the digestive vacuole (DV) membrane. (G) Representative fluorescence micrographs of *rbcn3l:loxP* parasites expressing V_1_B endogenously tagged with mNeonGreen (mNG). Yellow arrows indicate transects used to plot fluorescence intensity across the DV lumen and parasite cytoplasm (Cyt). (H,I) Ratio of maximum V_1_B-mNG fluorescence intensity at the DV membrane to that in the parasite cytosol, quantified in the first (H) and second (I) cycle post-induction. Individual and mean values are shown. *, *p* < 0.05; **, *p* < 0.01; two-sided paired *t*-test. N = 165 parasites from 5 biological replicates. **(J-L)** Membrane association of V-ATPase subunit V_o_a is unaffected by Rbcn3L loss. Approach and analysis were as in (G-I). *n.s.*, *p* > 0.05. N = 165 parasites from 5 biological replicates. PM2, plasmepsin II; mCh, mCherry; SEP, superecliptic pHluorin; DMSO, dimethyl sulfoxide; RAP, rapamycin; DIC, differential interference contrast. Scale bars, 5 µm.

We hypothesized that this pH imbalance would sensitize parasites to further deacidification of the DV. To test this, we assessed the sensitivity of *rbcn3l:loxP* parasites to the V-ATPase inhibitors concanamycin A and bafilomycin A_1_, using parasite DNA content in the second cycle as a readout. Upon RAP treatment, *rbcn3l:loxP* parasites became approximately 3.5-fold more sensitive to concanamycin A and 1.6-fold more sensitive to bafilomycin A_1_, whereas their sensitivity to WR99210, a control drug that inhibits folate biosynthesis, remained unchanged (Figure 4D-F). Together, these findings support a role for Rbcn3L in maintaining vacuolar pH homeostasis.

### Loss of Rbcn3L causes V_1_ sector dislocation

To determine whether the vacuolar pH imbalance in Rbcn3L-deficient parasites results from impaired V-ATPase assembly, we endogenously tagged the V_1_ sector subunit V_1_B with mNG in *rbcn3l:loxP* parasites and assessed its localization. In DMSO-treated controls, V_1_B consistently localized to the DVM, whereas RAP treatment markedly reduced its membrane association, with fluorescence instead appearing diffusely throughout the parasite (Figure 4G), resulting in a reduced DVM-to-cytosol signal ratio (Figure 4H,I). Tagging additional V-ATPase subunits revealed a similar loss of membrane association across the V_1_ sector, including V_1_A, V_1_C, and V_1_D, with dissociation generally more pronounced in the second cycle post-induction (Supplementary Figure S3). By contrast, the membrane association of the V_o_ sector subunit V_o_a remained unaffected by RAP treatment, suggesting that Rbcn3L contributes to V_1_-V_o_ coupling without being required for V_o_ membrane association (Figure 4J-L).

### V-ATPase integrity depends on nutrient availability

The cytosolic localization of V_1_ sector subunits in Rbcn3L-deficient parasites may reflect impaired *de novo* assembly, defective V_1_-V_o_ reassociation following sector dissociation, or both. We therefore investigated whether external stressors can induce V-ATPase sector dissociation in *Plasmodium* and whether the complex can subsequently reassemble.

To assess the effect of nutrient availability, we monitored the localization of subunit V_1_B following a 2-hour incubation in PBS. This treatment resulted in substantial redistribution of V_1_B from the DVM to the cytosol, indicating that nutrient deprivation can trigger V-ATPase sector dissociation (Figure 5A,B). This dissociation was reversible, as subsequent incubation in standard culture medium restored V_1_B membrane localization, consistent with reassociation of the V_1_ and V_o_ sectors (Figure 5A,B).

**Figure 5.**
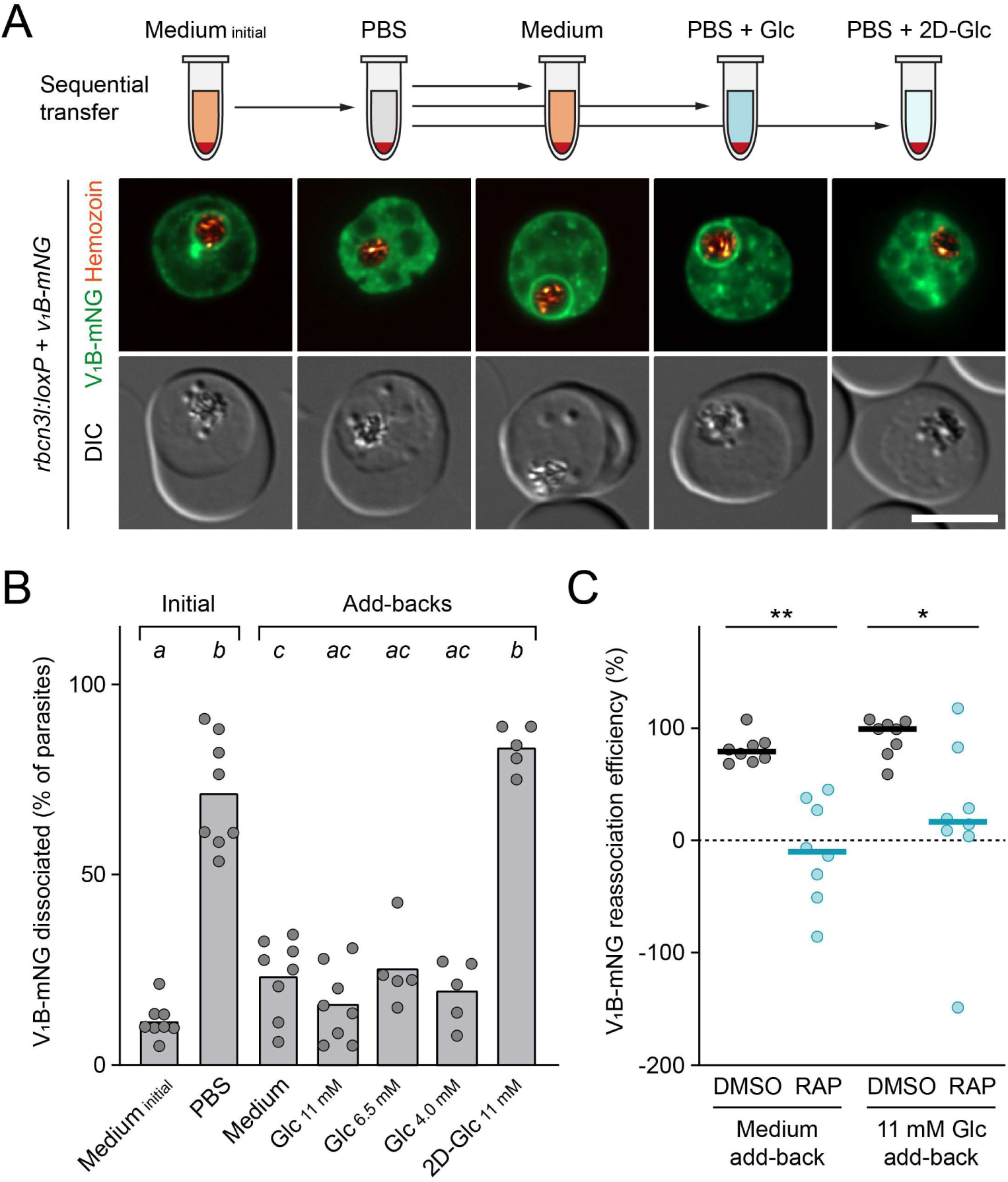
Rbcn3L mediates nutrient-dependent reassembly of the *Plasmodium* V-ATPase. **(A,B)** The V-ATPase disassembles upon nutrient deprivation and reassembles upon glucose resupplementation. (A) V_1_B-mNG localization was first assessed in parasites at 32 hours post-invasion under standard culture conditions. Parasites were then incubated in phosphate-buffered saline (PBS) for 2 hours to induce V-ATPase dissociation, before being transferred to complete culture medium or to PBS supplemented with glucose (Glc) or 2-deoxyglucose (2D-Glc) for 1 hour. The experimental workflow and representative fluorescence micrographs are shown. Hemozoin was visualized using two crossed polarizers. DIC, differential interference contrast. Scale bar, 5 µm. (B) Quantification of V_1_B-mNG dissociation. Individual and mean values are shown. Groups sharing at least one letter are not significantly different (*p* > 0.05), whereas groups sharing no letters differ significantly (*p* < 0.05); one-way ANOVA with Tukey’s multiple-comparisons test. N = 8 independent experiments, with some resupplementation conditions included in only 5 of the 8 replicates. **(C)** V-ATPase reassembly following nutrient deprivation requires Rbcn3L. V_1_B-mNG dissociation was quantified in dimethyl sulfoxide (DMSO)- and rapamycin (RAP)-treated *rbcn3l:loxP + v_1_B-mNG* parasites, as in (B). To account for differences in baseline dissociation, reassociation efficiency was calculated as: *(D_PBS_ – D_add-back_)/(D_PBS_ – D_InitialMedium_)*100*, where (D) denotes the degree of V_1_B-mNG dissociation under each condition. Individual and mean values are shown. *, *p* < 0.05; **, *p* < 0.01; two-sided paired *t*-test. N = 8 biological replicates.

We next investigated whether this reassociation depends on glycolytic activity. Supplementing PBS-treated parasites with 11 mM glucose, the supraphysiological concentration used in culture medium, was sufficient to restore V_1_B membrane localization within 1 hour (Figure 5A,B). Reassociation was also observed at physiological blood glucose levels, including concentrations associated with reduced food intake (4.0-6.5 mM) (*63*). In contrast, the non-glycolysable glucose analogue 2-deoxy-D-glucose failed to restore membrane association of V_1_B (Figure 5A,B). Together, these findings suggest that V-ATPase sector linkage is responsive to nutrient availability and that active glucose metabolism is required for V_1_-V_o_ reassociation.

### V-ATPase reassembly after nutrient deprivation requires Rbcn3L

To determine whether V-ATPase reassembly depends on Rbcn3L, we compared V_1_B reassociation following PBS exposure in DMSO- and RAP-treated *rbcn3l:loxP* parasites during the first cycle, using 32-hour-old parasites. Notably, RAP-treated parasites exhibited greater V_1_B dissociation than DMSO controls even before PBS exposure. To account for this difference, we normalized reassociation efficiency as *(D_PBS_ – D_add-back_)/(D_PBS_ – D_InitialMedium_)*100*, where *D* represents the degree of V_1_B dissociation under each condition. This normalization accounts for differences in baseline dissociation and the available dynamic range between conditions.

In DMSO-treated parasites, reassociation efficiency reached 82% following culture medium add-back and 92% following supplementation with 11 mM glucose (Figure 5C). In contrast, RAP-treated parasites showed efficiencies of −9% and 16%, respectively, indicating that Rbcn3L is critical for efficient reattachment of dissociated V_1_ sectors (Figure 5C). Together, these findings support a role for Rbcn3L as a bona fide member of the Rabconnectin/RAVE family, acting as a V-ATPase assembly chaperone that facilitates reversible association between the V_1_ and V_o_ sectors.

### HTCs accumulate in the absence of V-ATPase holoenzyme

During live-cell microscopy, we observed vesicular compartments in the cytoplasm of Rbcn3L-null parasites that were visible in the differential interference contrast (DIC) channel (Figure 6A). These structures were rarely observed in DMSO-treated controls but were present in 49% of RAP-treated parasites in cycle 1 and 65% in cycle 2 (Figure 6B,C). The number of vesicles varied substantially between parasites, reaching up to 25 per cell (Supplementary Figure S4A,B). To determine whether this phenotype is linked to impaired V-ATPase integrity or reflects an independent function of Rbcn3L, we also imaged *v_1_B:loxP* parasites and found that direct inactivation of this V_1_ sector subunit resulted in the accumulation of vesicles with similar morphology (Figure 6D,E and Supplementary Figure S4C).

**Figure 6.**
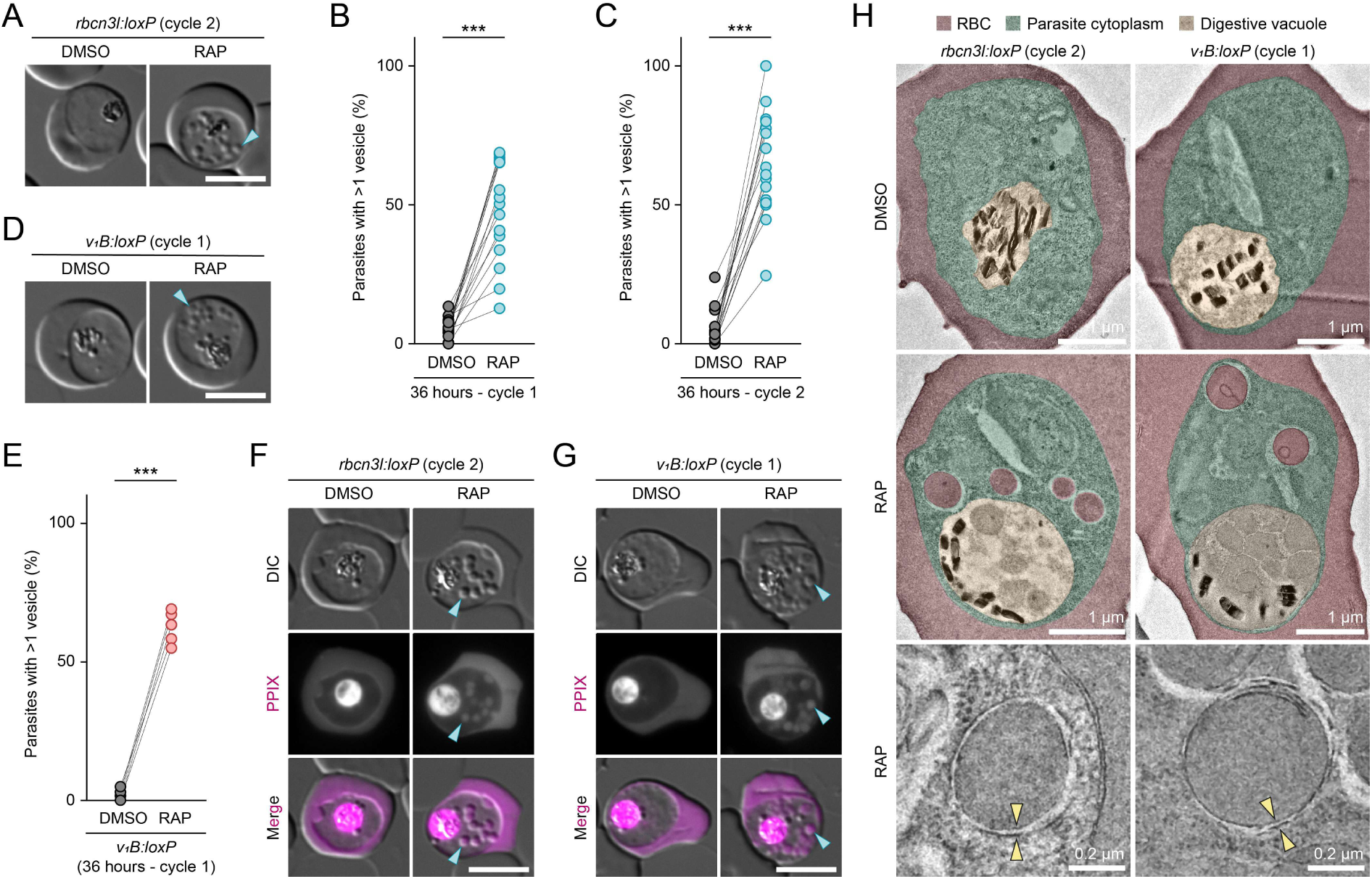
V_1_ sector detachment leads to accumulation of hemoglobin-filled vesicles. **(A-C)** Loss of Rbcn3L causes the accumulation of vesicular compartments visible by differential interference contrast (DIC; blue arrowhead) (A). Vesicle accumulation was quantified during the first (B) and second (C) cycle post-induction. Individual values are shown. ***, *p* < 0.001; two-sided paired *t*-test. N = 16 biological replicates. **(D,E)** Similar vesicles accumulate upon V_1_B inactivation during the first cycle. Analysis as in (A-C). N = 5 biological replicates. **(F,G)** Vesicles accumulating in the absence of Rbcn3L (F) or V_1_B (G) contain host cell cytosol (blue arrowheads). Infected erythrocytes were treated with 5-aminolevulinic acid to stimulate the production of fluorescent protoporphyrin IX (PPIX) by the host cell. **(H)** Parasites lacking Rbcn3L or V_1_B accumulate electron-dense compartments in the cytoplasm, bounded by a double membrane (yellow arrowheads). Transmission electron micrographs are pseudo-colorized for clarity. DMSO, dimethyl sulfoxide; RAP, rapamycin. Scale bars, 5 µm unless otherwise indicated.

We hypothesized that these compartments might represent HTCs that fail to fuse with the DV and therefore tested whether they contain host cell cytosol. To this end, *rbcn3l:loxP* and *v_1_B:loxP* parasites were cultured in the presence of 5-aminolevulinic acid (5-ALA), a heme precursor that induces the production of the fluorescent heme intermediate protoporphyrin IX (PPIX) in the RBC cytoplasm, allowing host-derived cytosolic material to be tracked by live-cell imaging (*64*). In DMSO-treated controls, PPIX was present in the host cell cytoplasm and accumulated in the parasite’s DV, consistent with endocytic uptake (Figure 6F,G). By contrast, both Rbcn3L- and V_1_B-deficient parasites displayed an additional PPIX pool within the DIC-visible vesicles, with signal intensities comparable to those in the host cell compartment (Figure 6F,G). This finding suggests that the vesicular structures contain RBC-derived material.

This interpretation was further supported by expressing mScarlet (mSc) fused to the N-terminal 108 amino acids of glycophorin-binding protein 130 (GBP130), a parasite protein exported into the RBC cytosol and subsequently reinternalized via endocytosis (*65*). As with PPIX labeling, the fusion protein localized to the host cell compartment and the DV in control parasites, whereas additional vesicle-associated signal was detected in V_1_B-deficient parasites (Supplementary Figure S4D). Transmission electron microscopy further revealed double-membrane-bounded cytoplasmic compartments containing electron-dense material in both Rbcn3L- and V_1_B-deficient parasites, consistent with the accumulation of HTCs (Figure 6H).

Together, these findings suggest that maintaining V-ATPase holoenzyme integrity through Rbcn3L is necessary for efficient trafficking of hemoglobin to the DV. The similar phenotypes observed following loss of either Rbcn3L or V_1_B further support the notion that the cellular defects associated with Rbcn3L deficiency arise primarily from impaired V-ATPase assembly and function.

### Loss of V-ATPase holoenzyme impairs HTC maturation

In other organisms, the V-ATPase has been implicated in membrane fusion, acting downstream of docking and *trans*-SNARE pairing (*66*). If a similar mechanism operates in *Plasmodium*, HTCs in V-ATPase-deficient parasites would be expected to contact the DV before fusion is impaired. However, HTCs accumulating in Rbcn3L- and V_1_B-deficient parasites were rarely associated with the DV. To characterize their distribution in more detail, we determined the position of individual HTCs along a line transect extending from the DV to the parasite periphery. In both Rbcn3L- and V_1_B-deficient parasites, HTCs were broadly distributed along this transect, with a bias towards the periphery, suggesting that HTC trafficking may be arrested at an early stage (Figure 7A,B).

**Figure 7.**
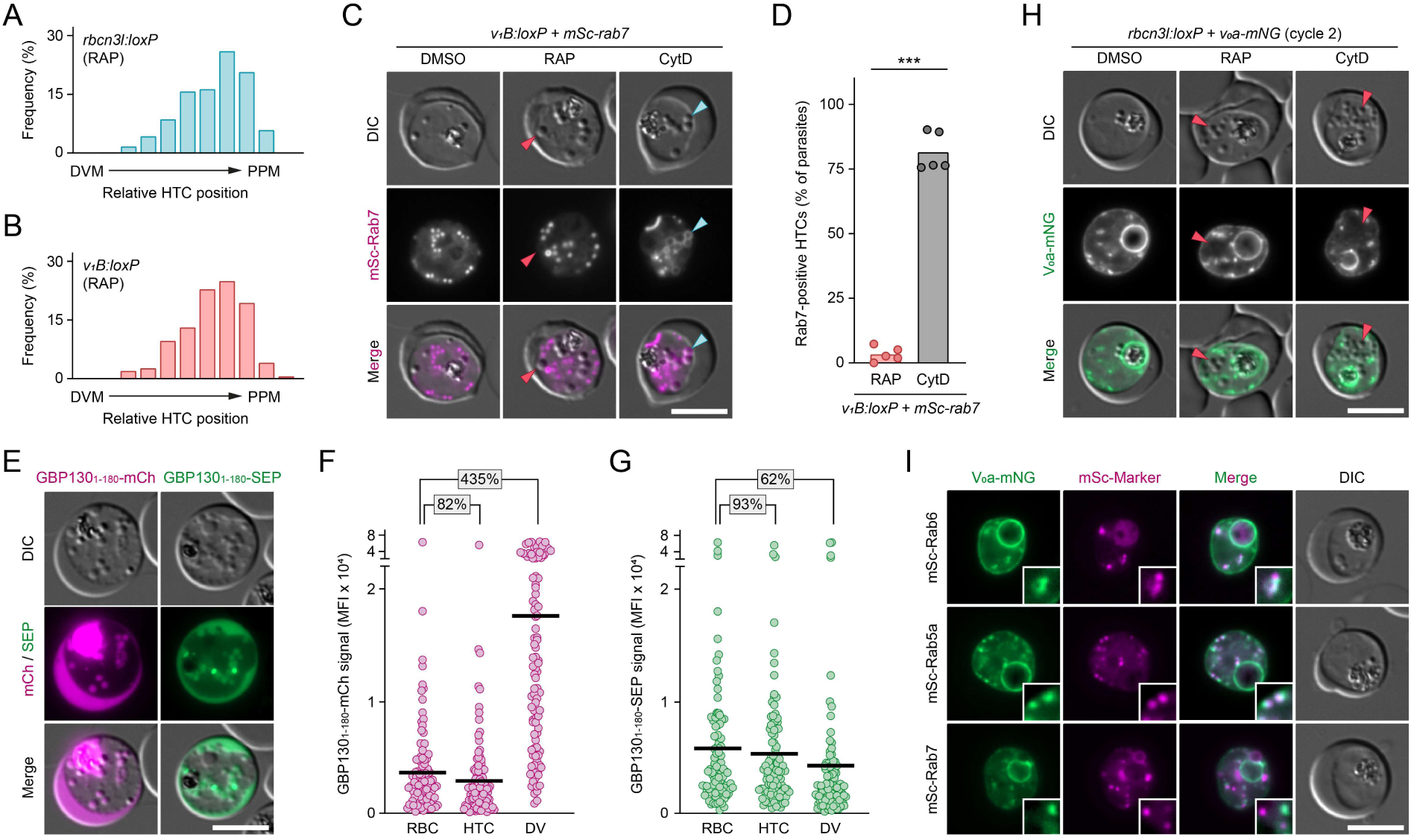
V-ATPase regulates endocytic trafficking upstream of the digestive vacuole without acidifying hemoglobin transport compartments. **(A,B)** Hemoglobin transport compartments (HTCs) accumulating in the absence of Rbcn3L (A) or V_1_B (B) are distributed throughout the parasite cytoplasm. HTC positions were determined along the shortest transect spanning the digestive vacuole membrane (DVM), the HTC, and the parasite plasma membrane (PPM). Positions were normalized to the total transect length and grouped into 10% bins. N = 144 HTCs across 88 parasites (A) and 374 HTCs across 146 parasites (B), from 3 independent experiments. **(C,D)** HTCs accumulating upon V_1_B inactivation fail to recruit Rab7. *v1B:loxP* parasites episomally expressing mScarlet (mSc)-Rab7 were treated with dimethyl sulfoxide (DMSO), rapamycin (RAP), or with cytochalasin D (CytD), which disrupts actin-dependent HTC transport. Representative fluorescence micrographs (C) and quantitative analysis (D) are shown. HTCs in RAP-treated parasites lack Rab7 (red arrowhead), whereas those in CytD-treated parasites are Rab7-positive (blue arrowhead). Individual and mean values are shown. ***, *p* < 0.001; two-sided paired *t*-test. N = 5 biological replicates. **(E-G)** The HTC lumen is not substantially acidified. (E) CytD-treated parasites expressing mCherry (mCh) or superecliptic pHluorin (SEP) fused to the export signal of glycophorin-binding protein 130 (GBP130). Mean fluorescence intensities (MFI) of mCh (F) and SEP (G) were quantified in the red blood cell (RBC), the HTCs, and the DV. N = 99 parasites from 3 independent experiments. **(H)** V-ATPase subunit V_o_a is not detected at HTCs in Rbcn3L-deficient parasites or following inhibition of HTC transport with CytD (red arrowheads). **(I)** V_o_a shows significant overlap with the Golgi-associated markers Rab6 and Rab5a, but not with the late endosomal marker Rab7. Insets show magnified views of punctate compartments. All Rab GTPases were expressed as episomal mSc fusion proteins. DIC, differential interference contrast. Scale bars, 5 µm.

To determine the maturation state of the accumulating HTCs, we expressed an mSc-Rab7 fusion protein from an episomal plasmid (*67*) in *v_1_B:loxP* parasites. In DMSO-treated controls, this late endosomal marker localized to multiple small punctate compartments throughout the parasite, with a faint cytosolic background signal (Figure 7C). As a positive control for mature HTCs, we treated parasites with cytochalasin D (CytD), which blocks actin-dependent HTC transport without affecting their maturation (*68, 69*). Circumferential mSc-Rab7 labeling was detected around accumulating HTCs in the majority of CytD-treated parasites, with 82% showing this pattern (Figure 7C,D). In contrast, robust mSc-Rab7 labeling of the HTC surface was rarely observed in V_1_B-deficient parasites, with only 3% showing partial association (Figure 7C,D). In these few parasites, the mSc-Rab7 signal was primarily localized in the narrow spaces between adjacent HTCs, likely reflecting spatial constraints within the crowded cytoplasm rather than genuine surface labeling. These observations suggest that, in the absence of a functional V-ATPase holoenzyme, HTCs fail to acquire late endosomal identity, potentially contributing to their impaired trafficking towards the DV. The early maturation arrest further suggests that this function of the proton pump is unlikely to depend on its DVM-localized pool.

### The HTC lumen is not substantially acidified

Since the V-ATPase drives endosomal maturation in other systems by progressively acidifying the endosomal lumen (*32*), we investigated whether a similar mechanism contributes to HTC maturation in *P. falciparum*. To assess HTC luminal pH, we generated a transgenic parasite line expressing mCh-SEP fused to the exported parasite protein histidine-rich protein II (HRP2) (*70*), with the aim of tracking the pH biosensor from the RBC cytosol along the endocytic pathway. While mCh showed the expected localization pattern, efficient SEP export was observed in only a small subset of parasites (Supplementary Figure S5). In most parasites, SEP instead accumulated in intensely fluorescent puncta at the parasite periphery, potentially reflecting difficulties in translocating two consecutive fluorescent proteins across the parasitophorous vacuole membrane (Supplementary Figure S5).

We therefore adopted an alternative strategy, generating two independent parasite lines that episomally expressed either mCh or SEP fused to a GBP130-based export signal. The parasites were then treated with CytD to induce the accumulation of mature HTCs. Both fluorophores were efficiently trafficked to the RBC cytosol (Figure 7E). As expected, the pH-insensitive mCh signal was strongly enriched in the DV, where its intensity was more than fourfold higher than in the RBC cytosol, reflecting continuous accumulation through endocytic uptake (Figure 7E,F). In contrast, the DV-associated SEP signal was weaker than that in the RBC cytosol, consistent with acid-induced fluorescence quenching (Figure 7E,G).

If HTCs undergo luminal acidification, SEP fluorescence would be expected to be substantially reduced in HTCs relative to the RBC cytosol, whereas pH-insensitive mCh fluorescence should remain comparable between the two compartments. Indeed, mCh intensity in CytD-induced HTCs was only marginally lower than in the RBC, reaching 82% of the host-cell cytosolic signal (Figure 7F). This modest reduction likely reflects differences in compartment size and provides a pH-insensitive baseline for comparison. Importantly, SEP fluorescence was also comparable between the two compartments, with the HTC-associated signal reaching 93% of that in the RBC cytosol (Figure 7G). Together, these findings indicate that the HTC lumen is not substantially acidified.

### V-ATPase is not associated with HTCs

Although HTCs showed no evidence of substantial luminal acidification, we reasoned that the V-ATPase could still contribute to their maturation through a non-catalytic function at the outer HTC membrane. To investigate this possibility, we examined the subcellular distribution of mNG-tagged subunit V_o_a in *rbcn3l:loxP* parasites. In DMSO controls, V_o_a localized predominantly to the DVM, but was also detected at the parasite periphery and in discrete foci throughout the cell (Figure 7H). Notably, V_o_a was undetectable on HTCs following either RAP-induced Rbcn3L inactivation or CytD treatment, arguing against a direct role for V-ATPase at the outer HTC membrane (Figure 7H).

Instead, we hypothesized that the function of the proton pump in HTC maturation might be linked to a secondary V-ATPase pool located in a non-endocytic compartment, such as the Golgi apparatus, which may laterally contribute to HTC development. We reasoned that the punctate V_o_a-positive foci might represent such a compartment and therefore examined their colocalization with the episomally expressed trans-Golgi marker mSc-Rab6 (*71, 72*). V_o_a- and Rab6-positive puncta occupied the same cellular regions where they exhibited substantial but incomplete overlap, potentially reflecting the recruitment of V-ATPase to distinct Golgi subregions (Figure 7I). We also examined the colocalization of V_o_a with mSc-tagged Rab5A, which was recently reported to mark a compartment or subregion downstream of, and closely associated with, the trans-Golgi network (*73*). Again, we observed striking co-distribution thoughout the cell and substantial but incomplete overlap (Figure 7I). By contrast, colocalization of V_o_a with the late endosomal marker Rab7 revealed distinct staining patterns, with the two markers labelling separate structures and showing no appreciable association (Figure 7I). Although further studies are required to define the function of this particular V-ATPase pool, our findings support a model in which a V-ATPase subpopulation upstream of the DVM contributes to HTC maturation.

In conclusion, we characterize a highly divergent Rabconnectin-3 ortholog in *P. falciparum* and demonstrate that it is essential for V-ATPase holoenzyme formation by enabling the reassociation of its sectors. We further show that this process is critical not only for vacuolar pH homeostasis and DV function but also for an additional role of V-ATPase in early HTC maturation and trafficking.

## DISCUSSION

In this study, we identify Rbcn3L as a key factor in V-ATPase holoenzyme assembly and show that its disruption compromises proton pump integrity, vacuolar acidification, and endocytic trafficking in *P. falciparum*. We find that V-ATPase sector association is reversible and responsive to glucose availability. Other conditions may also trigger V-ATPase disassembly, but in our experimental setup, glucose concentrations associated with low food intake were sufficient to restore V-ATPase integrity following complete nutrient deprivation. This suggests that blood-stage parasites are unlikely to encounter conditions *in vivo* that cause substantial V-ATPase disassembly. Inducible V_1_ dissociation may therefore represent an evolutionarily conserved adaptation of limited physiological relevance during the blood stage, but one that may serve a more important function in other host environments, where availability of glycolysable carbon sources is more variable, such as in the mosquito hemolymph (*74*).

The essential role of Rbcn3L during blood-stage development may instead lie in promoting the association of newly synthesized V-ATPase sectors and facilitating their reassembly following spontaneous dissociation. Alternatively, reversible V-ATPase disassembly may serve as a regulatory mechanism to fine-tune DV pH, with excessive acidification promoting V_1_ dissociation and alkalinization favoring holoenzyme assembly. In yeast, chloroquine-induced vacuolar alkalinization prevents V-ATPase dissociation, suggesting that luminal pH may regulate V_1_ sector attachment to match the acidification requirements of the vacuole (*75*).

We did not directly assess whether glucose withdrawal or Rbcn3L inactivation compromises the integrity of the individual V_1_ and V_o_ subcomplexes. However, the rapid glucose-induced reassembly of the holoenzyme and the preservation of DV morphology suggest that the V_o_ sector remains largely intact, given that its disruption is typically accompanied by DV fragmentation (*9, 52*). Rbcn3L knockout phenocopied V_1_B deletion across all examined phenotypes, implicating the protein in V-ATPase holoenzyme activity. Our functional analyses therefore support a role for Rbcn3L as a V-ATPase assembly chaperone, strengthening its assignment to the RAVE/Rabconnectin-3 family. The extensive low-complexity regions, which obscure the sequence and structural signatures of this protein family in Rbcn3L, could represent adaptations to the specific architecture of the parasite’s V-ATPase complex. This interpretation would be consistent with the widespread occurrence of intrinsically disordered regions throughout the *P. falciparum* proteome, including in several V-ATPase subunits (*76*).

Although the signal of mNG-tagged Rbcn3L was often observed at or near the DVM, its precise subcellular localization remained difficult to establish due to low expression levels and functional interference caused by the mNG tag. Repeated attempts to generate parasites co-expressing Rbcn3L-mNG and V_o_a-mCh were unsuccessful, raising the possibility that dual tagging disrupts Rbcn3L–V-ATPase interactions required for holoenzyme assembly. However, we recently found Rbcn3L to be enriched in immunoprecipitates of the parasite’s autophagy-related protein 18 (*52*), a phosphoinositide-binding protein implicated in coordinating diverse processes at the DVM, providing further support for Rbcn3L localization to this membrane (*52, 77, 78*).

It remains unclear whether Rbcn3L functions independently or together with other parasite proteins as part of a larger complex. The *P. falciparum* genome encodes no proteins with recognizable similarity to Rav2 or ROGDI. However, given the extensive sequence divergence observed for Rbcn3L, highly divergent homologues of these proteins may likewise remain unrecognized. Alternatively, the unusually large size of Rbcn3L may indicate that functions performed by multiple RAVE/Rabconnectin-3 complex components in other eukaryotes are consolidated within this single parasite protein.

The only other recognizable RAVE-related protein encoded in the parasite genome is Skp1. Studies in *P. falciparum* and the rodent malaria parasite *P. berghei* have shown that Skp1 is part of a multifunctional E3 ubiquitin ligase complex essential for parasite survival, with roles in cellular organization across sexual and asexual stages (*54, 79, 80*). These include nuclear and centrosome segregation, microtubule organization, and the biogenesis of organelles involved in invasion and motility (*54, 79, 80*). Although these studies have not addressed a potential involvement of Skp1 in V-ATPase assembly, its functional versatility makes such a role conceivable (*53*). However, even in yeast, where Skp1 is an integral component of RAVE, its contribution to the complex appears limited, as selective disruption of the Skp1–Rav1 interaction did not measurably affect V-ATPase assembly or activity (*81*).

We have previously shown that disruption of individual V_o_ subunits causes DV fragmentation and HTC accumulation, suggesting that the V_o_ sector contributes to the fusion–fission equilibrium at the DVM (*9, 52*). Intriguingly, we now find that disruption of V_1_ sector integrity similarly impairs HTC fusion with the DV, despite preserving V_o_ integrity and DV morphology. HTC accumulation in V_o_-deficient parasites may therefore reflect impaired organelle acidification rather than the loss of non-catalytic functions specific to this sector.

HTCs accumulating upon Rbcn3L or V_1_B disruption were typically located away from the DV and failed to recruit Rab7, implicating the V-ATPase in early trafficking or maturation steps upstream of the DV. Surprisingly, subunit V_o_a was absent from HTCs, both following Rbcn3L inactivation and when actin-dependent HTC transport was blocked. Consistent with this observation, we detected no substantial acidification of the HTC lumen. This finding agrees with previous observations showing that the weak-base pH probe LysoSensor Blue does not accumulate in PM2-positive vesicles thought to represent HTCs (*82*). Because our biosensor was incorporated into the internal HTC lumen, we cannot exclude the possibility that the space between the two HTC membranes undergoes V-ATPase-independent acidification. Nevertheless, our findings demonstrate that HTC development in *Plasmodium* parasites does not involve the progressive, V-ATPase-mediated luminal acidification that typically accompanies endosomal maturation in other eukaryotes.

In light of these findings, we hypothesized that the V-ATPase localizes to alternative compartments that contribute to early HTC maturation, potentially including the Golgi apparatus, which exchanges trafficking cargo with endosomes in other eukaryotes. In these organisms, the trans-Golgi network is acidified by the V-ATPase, but typically to a lesser extent than vacuoles and lysosomes (*83, 84*). The *Plasmodium* blood-stage Golgi apparatus is highly unconventional, lacking the characteristic stacked cisternae of most eukaryotes and instead comprising a rudimentary system of dispersed cis- and trans-Golgi compartments (*72, 85*). We detected V_o_a in close proximity to the trans-Golgi marker Rab6 (*72*) and the associated Rab5A-positive domain (*73*), with punctate signals occupying the same cellular regions. Although Rab5 proteins are typically linked to endocytosis, recent findings suggest that the Rab5A-positive compartment in malaria parasites instead serves a non-endocytic role in post-Golgi trafficking and is closely associated with the trans-Golgi network (*73*). Despite the striking co-distribution of V_o_a and these markers, their incomplete overlap prevents us from definitively assigning the punctate V-ATPase structures to the Golgi apparatus. Nevertheless, a previous BioID study identified V_o_a in proximity to the vesicle adaptor AP-4, which localizes primarily to the trans-Golgi network (*86*).

In yeast, two V_o_a isoforms enable differential regulation of V-ATPase pools targeted to the Golgi apparatus and vacuole (*87, 88*). Notably, V-ATPases containing the Golgi-specific isoform do not undergo dissociation in response to glucose deprivation and assemble independently of RAVE (*87, 89*). In contrast, *Plasmodium* encodes only a single V_o_a isoform, suggesting that differential regulation of distinct V-ATPase pools may instead depend on their subcellular environments and associated regulatory machinery. Future studies defining the molecular context of the V-ATPase and investigating its potential role in Golgi-mediated trafficking will help clarify the functional significance of this secondary V-ATPase pool in the parasite. The early HTC maturation defect caused by Rbcn3L inactivation suggests that this chaperone contributes to the biogenesis and maintenance of both V-ATPase pools – at the DVM and more upstream.

By examining Rab7 localization in V-ATPase-defective mutants and following CytD treatment, we describe, to our knowledge for the first time, two distinct HTC maturation states. In other eukaryotes, early endosomes are typically characterized by the recruitment of Rab5, which is progressively replaced by Rab7 during maturation (*90, 91*). In *Plasmodium*, however, the three Rab5 paralogues have distinct localization patterns and functions that make them unsuitable as early HTC markers. As discussed above, Rab5A marks a Golgi-associated subdomain, with BioID analysis placing Rab5C in close proximity (*73*). Rab5B, by contrast, participates in endocytosis, but its localization to both HTCs and the DVM precludes its use as a stage-specific marker (*6*). Similarly, cargo proteins and the phosphoinositide PI3P are present throughout the entire endocytic pathway and therefore cannot distinguish early from later HTC stages (*8, 52, 65*). Thus, while we establish Rab7 as a robust marker of late HTCs, specific markers of early HTCs remain unavailable.

Several proteins involved in hemoglobin trafficking have been characterized in recent years, with their inactivation leading to HTC accumulation, *e.g*., (*6, 8, 65, 67, 92*). However, the lack of markers distinguishing HTC maturation states limits our ability to determine where and how these proteins act along the endocytic pathway. Addressing this gap will additionally require reference mutants in which HTC maturation is arrested at defined stages. For example, conditional inactivation of DVM-localized SNARE proteins could block HTC–DV fusion at the final step of the pathway, providing a late-stage reference for investigating changes in HTC composition, morphology, and function. Establishing such reference points will be an important priority for future studies aimed at resolving the individual steps of endocytic maturation in malaria parasites.

## METHODS

### Parasite cultivation and synchronization

*P. falciparum* parasites were cultured in deidentified human RBCs (B^+^, Universitätsklinikum Hamburg-Eppendorf) suspended in Roswell Park Memorial Institute 1640 medium (RPMI 1640; Pan Biotech, P04-180450) supplemented with 0.5% AlbuMax II (Thermo Fisher Scientific, E002000IM). Cultures were maintained at 37°C in an atmosphere containing 1% O_2_, 5% CO_2_ and 94% N_2_. For synchronization, mature schizonts were enriched by centrifugation over a 60% Percoll cushion (Cytiva, 17089101) and allowed to invade fresh RBCs for 2 hours under constant agitation. Residual schizonts were subsequently removed by a second Percoll gradient, followed by treatment of infected RBCs with 5% sorbitol (Carl Roth, 6213) to obtain synchronous ring-stage populations. Parasitemia was assessed either by microscopy of Giemsa (Merck, 1.09204)-stained blood smears or by flow cytometry of SYBR Green (Merck, S9430)-stained RBCs. Where necessary, parasitemia was adjusted by dilution with uninfected RBCs.

For conditional reverse-genetic experiments, *rbcn3l:loxP* lines and their derivative mutants were exposed to either 20 nM RAP (Clontech Laboratories, Cay13346) or the corresponding vehicle control, DMSO (Carl Roth, 7029.1), while *rbcn3l-mng:glms* parasites were treated with 2.5 mM glucosamine (Merck, G1514) or PBS. Both treatments were initiated at the ring stage and maintained throughout subsequent development. Knockout of V_1_B was induced at 20 hours post-invasion. Unless stated otherwise, phenotypic analyses were performed at 36 hours post-invasion during the first and second intraerythrocytic cycles. For second-cycle analyses, mature schizonts from the first cycle were subjected to a further synchronization step.

### Generation and validation of transgenic parasites

The *rbcn3l:loxP* line was generated through two sequential rounds of Cas9-mediated genome editing, introducing a *loxP*-containing intron into the N-terminal region of the Rbcn3L locus and a second *loxP* site downstream of the stop codon. Each modification was achieved by co-transfecting DiCre-expressing B11 parasites (*61*) with 20 µg of a circular guide plasmid inducing double-strand cleavage and 60 µg of an AhdI-linearized repair template. Guide plasmids were generated by annealing complementary, site-specific oligonucleotides and cloning them into the BbsI-digested pDC2-Cas9-hDHFRyFCU plasmid, which contains both the Cas9 expression cassette and the WR99210 resistance marker (*60*). Repair templates were generated by commercial gene synthesis (Azenta GENEWIZ) and included recodonized sequences to prevent unwanted recombination events and continued Cas9-mediated cleavage following successful genome editing.

For transfections, approximately 10^8^ Percoll-enriched mature schizonts were electroporated using an Amaxa 4D Nucleofector system (Lonza). Following electroporation, the parasites were directly transferred to fresh RBCs to allow invasion. Selection with 2.5 nM WR99210 (Jacobus Pharmaceutical) was initiated 24 hours post-transfection and maintained for 4 days. Transgenic parasite clones were isolated 10 days later using a previously established plaque assay (*93*). Endogenous tagging of PM2, V_1_A, V_1_B, V_1_C, V_1_D, and V_o_a was also achieved by Cas9-mediated genome editing using previously established repair templates and guide plasmids (*9, 52*). For endogenous tagging of PM2 or HRP2 with the ratiometric pH biosensor, the fluorescent tags in the pm2-mNG (*9*) and hrp2-mCh (*52*) repair templates were replaced with mCh-SEP using Gibson assembly.

The *rbcn3l-mng:glms* parasite line was generated in a 3D7 genetic background using the SLI system (*58*). The C-terminal sequence of Rbcn3L was cloned in-frame into the pSLI-PF3D7_1476700-mNeonGreen-glmS plasmid (*94*) using the NotI and MluI restriction sites. Following transfection with 60 µg of circular plasmid, parasites were maintained under WR99210 selection until resistant populations emerged, after which 0.4 mM neomycin (Merck, N1142) was applied to enrich for integrants. Genomic modifications were confirmed by diagnostic PCR using the primer combinations listed in Table S1. The clonality of fluorescently tagged parasite lines was further verified by live fluorescence microscopy.

The mSc-Rab5a (*67*), mSc-Rab6 (*71*), mSc-Rab7 (*67*), GBP130_1-108_-mSc (*65*), GBP130_1-108_-mCh, and GBP130_1-108_-SEP constructs were episomally expressed under continuous selection with 0.9 µM DSM1 (BEI Resources, MRA-1161). The GBP130_1-108_-mCh plasmid was generated by replacing the citrate synthase leader sequence in the pNMD3:Mito-mCherry-DHODH plasmid (*95*) with the GBP130_1-180_ coding sequence. The GBP130_1-180_-SEP construct was then obtained by replacing mCh with SEP. Both cloning steps were performed using Gibson assembly. All parasite lines used in this study are listed in Table S2.

### RNA isolation and quantitative real-time PCR

To obtain RNA samples for quantitative real-time PCR, DMSO- and RAP-treated *rbcn3l:loxP* parasites were harvested at 44 hours post-invasion in the first cycle. Cell pellets were lysed in 20 volumes of pre-warmed TRIzol (Invitrogen, 15596018) and stored at −80°C. Upon thawing, 1/10 volume of ice-cold 1-bromo-3-chloropropane (Merck, B9673) was added. Samples were vigorously shaken, incubated for 3 minutes at room temperature, and centrifuged at 19,480 x *g* at 4°C. The aqueous phase was transferred to a fresh tube, mixed with an equal volume of 70% ethanol and used for RNA purification using the RNeasy Mini Kit (Qiagen, 74104), including on-column DNase I treatment (Qiagen, 79254). Genomic DNA contamination was assessed by qPCR using 100 ng RNA and the MAHRP1 primer pair (Table S1). If necessary, DNase I treatment was repeated in solution until no DNA contamination was detectable. cDNA was subsequently synthesized from approximately 150 ng of RNA using SuperScript III Reverse Transcriptase (Invitrogen, 18080-044) and random hexamers (Invitrogen, 48190-011) at 50°C for 1 hour.

Quantitative real-time PCR was performed using a LightCycler 480 (Roche) and the associated software (version 1.5). Reactions contained 1:4-diluted cDNA, QuantiTect SYBR Green PCR reagent (Qiagen, 204145) and 0.3 μM of each primer in a final volume of 10 μL. Following an initial incubation at 95°C for 15 minutes, amplification was performed for 40 cycles (95°C for 15 seconds and 60°C for 1 minute), followed by melting curve analysis (60-95°C) to confirm primer specificity. Three biological replicates were analyzed, each in technical duplicate. Intact and truncated Rbcn3L transcripts were quantified using primer pairs spanning the N-terminal *loxP* site, specific for the non-excised and excised versions of the gene, respectively (Table S1). Expression was normalized to arginyl-tRNA synthetase (Table S1). Ct values were calculated using the built-in fit points analysis function, and relative expression was corrected for primer amplification efficiency. Efficiencies were determined using serial dilutions of genomic DNA from DMSO- and RAP-treated parasites spanning six orders of magnitude (10 ng-0.0001 ng) and were comparable between primer pairs.

### Assays of parasite replication and drug sensitivity

Growth assays were initiated with ring-stage parasites at an initial parasitemia of 0.1% and a hematocrit of 2%. Parasitemia was monitored by flow cytometry every 48 hours over four consecutive cycles. For this purpose, cultures were stained with SYBR Green (1:10,000) for 40 minutes, followed by a 40-minute destaining step in complete culture medium. Samples were then analyzed using a NovoCyte 3000VYB flow cytometer equipped with a NovoSampler Pro (Agilent), and the percentage of SYBR Green-positive infected RBCs was determined. In parallel, Giemsa-stained blood smears were prepared at defined time points and examined by light microscopy to assess parasite maturation and morphology.

To assess parasite susceptibility to bafilomycin A_1_ (Merck, 19-148), concanamycin A (Merck, C9705) and WR99210, synchronized ring-stage *rbcn3l:loxP* parasites were seeded at 2% parasitemia and 2% hematocrit in 96-well black-bottom plates (Thermo Fisher Scientific, 137101). Cultures were exposed to RAP or DMSO, together with serial twofold dilutions of the respective compounds, in a final volume of 200 µL per well. At 68 hours post-invasion, cells were lysed and DNA was stained with SYBR Gold (1:10,000; Thermo Fisher Scientific, S11494), as previously described (*96*). Fluorescence was measured using a GENios plate reader (Tecan) at excitation and emission wavelengths of 485 nm and 535 nm, respectively. Raw fluorescence values were corrected for background using uninfected RBC controls and normalized to the minimum and maximum fluorescence values.

### Quantitative light and fluorescence microscopy

Light and fluorescence microscopy were performed using a DM6 B microscope equipped with a K8 B/W camera, a K3C color camera, and two orthogonally oriented polarization filters to facilitate in situ visualization of hemozoin crystals (all from Leica).

All fluorescence imaging experiments were performed with live cells. Parasite area was determined by manual outlining based on the DIC channel, whereas DV size was assessed by delineating the region of vacuolar autofluorescence in the red channel. Fluorescence signals were quantified as mean intensity, maximum intensity or raw integrated density, as appropriate, with background subtraction applied to all measurements.

To assess the distribution of mNG-tagged V-ATPase subunits between the DV and parasite cytoplasm, fluorescence intensity profiles were generated along 2.5-µm line scans crossing the DVM. In addition, fluorescence intensities were measured in randomly selected regions within the DVM and parasite cytoplasm. Membrane association was then expressed as the ratio of the corresponding maximum fluorescence intensities.

To investigate the role of Rbcn3L in V-ATPase reassembly, DMSO- and RAP-treated *rbcn3l:loxP + v_1_B-mng* parasites were subjected to nutrient starvation at 32 hours post-invasion in the first-cycle. Parasites were incubated in PBS for 2 hours and subsequently transferred to either culture medium or to PBS supplemented with glucose (4, 6.5, or 11 mM; Merck, G8270) or 2-deoxy-D-glucose (11 mM; Merck, D8375) for an additional hour. Parasites were imaged live at each time point, and the fraction exhibiting V_1_B dissociation was determined. Nutrient-dependent V-ATPase reassembly was quantified in DMSO- and RAP-treated parasites as V_1_B reassociation efficiency (*RE*), normalized to the initial level of dissociation (*D*), according to the following equation: *RE = (D_PBS_ – D_add-back_)/(D_PBS_ – D_InitialMedium_)*100*.

Vacuolar pH was assessed using the PM2-mCh-SEP biosensor. The DV was manually delineated and the ratio of the maximum SEP to mCh intensity was determined. To assess pH along the endocytic pathway, parasites expressing GBP130_1-108_-mCh or GBP130_1-108_-SEP were treated with 10 µM CytD (Cayman Chemical, 11330) at 31 hours post-invasion and imaged 5 hours later. Mean fluorescence intensities were measured in randomly selected regions within the host-cell cytosol, HTCs, and DV.

For PPIX-mediated visualization of the host-cell cytosol, cultures were supplemented with 200 µM 5-aminolevulinic acid (Merck, A3785) at 28 hours post-invasion. HTCs were identified and counted in the DIC channel and were readily distinguishable from DV-associated neutral lipid bodies based on their distinct contrast.

### Transmission electron microscopy

For transmission electron microscopy analysis, infected RBCs were enriched 36 hours post-invasion using Percoll gradient centrifugation. The cells were fixed in 2.5% glutaraldehyde (Electron Microscopy Sciences, 16210) and 2% paraformaldehyde (Electron Microscopy Sciences, 15713-S) in 0.05 M sodium cacodylate buffer (Electron Microscopy Sciences, 11650, pH 7.2) for 2 hours. Following fixation, the cells were post-fixed in 2% osmium tetroxide (Electron Microscopy Sciences, 19170) for 40 minutes and subsequently contrasted with 0.5% uranyl acetate (Science Services, 22400-2) for 30 minutes. The samples were then dehydrated through a graded ethanol series and embedded in epoxy resin (Electron Microscopy Sciences, 14120). Ultrathin sections (60 nm) were cut using an Ultracut U7 ultramicrotome (Leica) and collected on 300-mesh copper grids (Science Services, G300H-Cu). Images were acquired using a Tecnai Spirit transmission electron microscope (Thermo Fisher Scientific) equipped with a LaB_6_ filament and operated at an accelerating voltage of 80 kV.

### Software and statistics

Statistical analyses were performed using GraphPad Prism (version 10.4.1). Comparisons between two conditions derived from the same starting culture were performed using two-sided paired *t*-tests. Comparisons among multiple groups were conducted using one-way ANOVA followed by Tukey’s post hoc test, while time-course data were analyzed using two-way ANOVA. IC_50_ values were calculated by non-linear regression using the “log(inhibitor) vs. response – Variable slope (four parameters)” model. All statistical analyses were performed on the mean values of independent biological replicates rather than on individual parasites.

Microscopy images were acquired using Leica Application Suite X (version 3.7.6.25997) and analyzed and processed using FIJI (version 2.16.0/1.54p). Flow cytometry data were analyzed using Agilent NovoExpress (version 1.6.1). Protein domain annotations were obtained from the SMART server (*97*), and a structural model of the C-terminal 1,200 amino acids of Rbcn3L was predicted using the AlphaFold 3 server (*56*). Graphs were generated using GraphPad Prism, and figures were assembled in Adobe Illustrator (version 28.0.0.88).

### Use of generative artificial intelligence

During the preparation of this manuscript, ChatGPT (OpenAI) was used solely for language editing. The authors take full responsibility for the manuscript’s content and accuracy.

## AUTHOR CONTRIBUTIONS

Conceptualization: JMM

Methodology: MS, VAM, HvT, AB, KS-H, JMM Investigation: MS, VAM, HvT, KS-H

Data Curation and Analysis: MS, VAM, HvT, AB, KS-H, JMM Funding Acquisition: VAM, T-WG, JMM

Writing – Original Draft: MS, JMM

Writing – Review & Editing: MS, VAM, HvT, AB, T-WG, KS-H, JMM

## DATA AVAILABILITY

All data supporting the findings of this study are included in the article and its supplemental materials. Source data are provided with this paper. DNA constructs and transgenic parasite lines used in this study are available upon reasonable request.

## ACKNOWLEDGEMENTS

We thank our current and former group members Monja Paasche, Anna-Lena Sandtmann, Elise Mennenga, and Leonard Uhler for their technical assistance. Andrés Guillén Samander of the Bernhard Nocht Institute for Tropical Medicine in Hamburg kindly provided the DNA template for the mCh-SEP biosensor. We are grateful to Dave Richards of Université Laval in Québec and Tobias Spielmann of the Bernhard Nocht Institute for Tropical Medicine in Hamburg for permission to use the GBP130_1-108_-mSc, mSc-Rab5a, and mSc-Rab7 plasmids.

## Supplementary Material

**Supplementary Figure S1.**
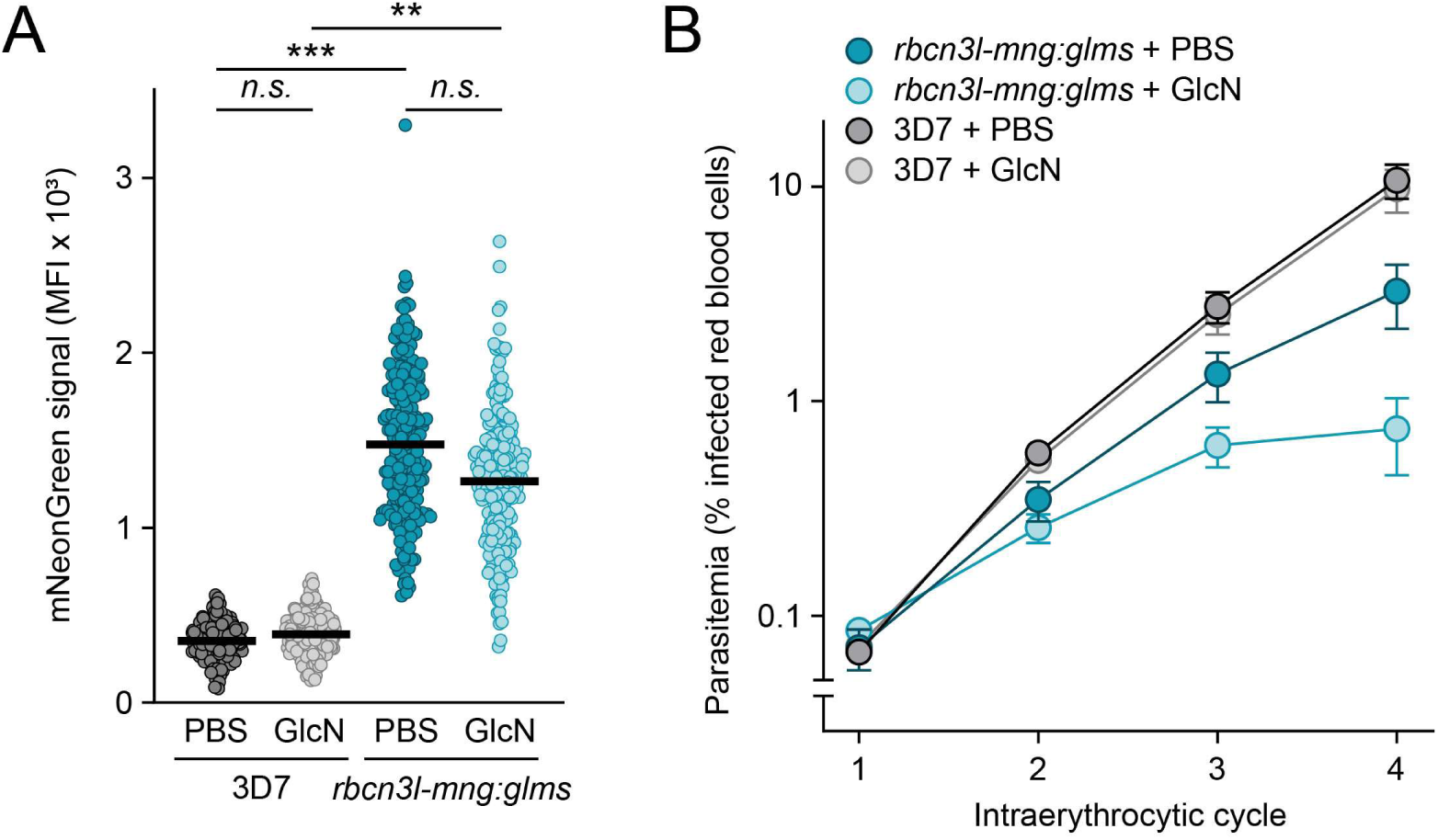
The *rbcn3l-mng:glms* parasite line exhibits inefficient knockdown and impaired replication. **(A)** Quantitative fluorescence microscopy reveals limited knockdown efficiency following induction with 2.5 mM glucosamine (GlcN). Parasites treated with phosphate-buffered saline (PBS) served as the non-induced control, while parental 3D7 parasites were used as a non-fluorescent background reference. Individual and mean values are shown. *n.s*., *p* > 0.05; **, *p* < 0.01; ***, *p* < 0.001; one-way ANOVA with Tukey’s multiple-comparisons test. N > 220 parasites from 7 independent experiments. MFI, mean fluorescence intensity. **(B)** Growth curves showing parasitemia over four consecutive cycles. Data are shown as mean ± SEM. N = 3 biological replicates with 3 technical replicates each.

**Supplementary Figure S2.**
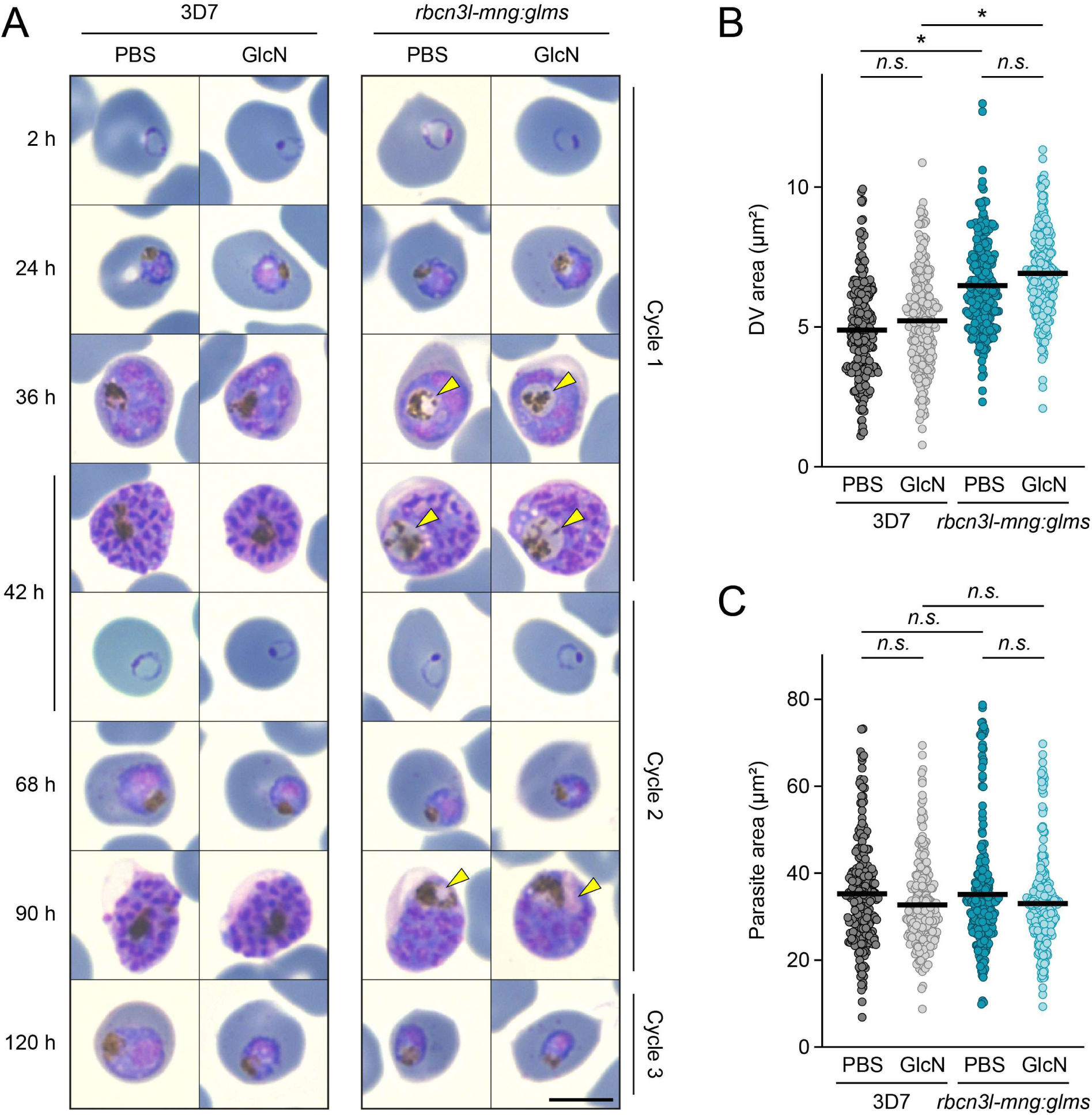
Vacuolar swelling in *rbcn3l-mng:glms* parasites. 3D7 and *rbcn3l-mng:glms* parasites were treated with phosphate-buffered saline (PBS) or 2.5 mM glucosamine (GlcN) from the ring stage onward. **(A)** Parasite morphology over three consecutive cycles as observed by Giemsa staining. Yellow arrowheads denote a swollen digestive vacuole (DV). Scale bar, 5 µm. **(B,C)** *rbcn3l-mng:glms* parasites exhibit DV swelling at 36 hours post-invasion in the first cycle, irrespective of knockdown induction (B), whereas parasite size remains unchanged (C). Individual and mean values are shown. *n.s.*, *p* > 0.05; *, *p* < 0.05; one-way ANOVA with Tukey’s multiple-comparisons test. N > 226 parasites from 7 biological replicates.

**Supplementary Figure S3.**
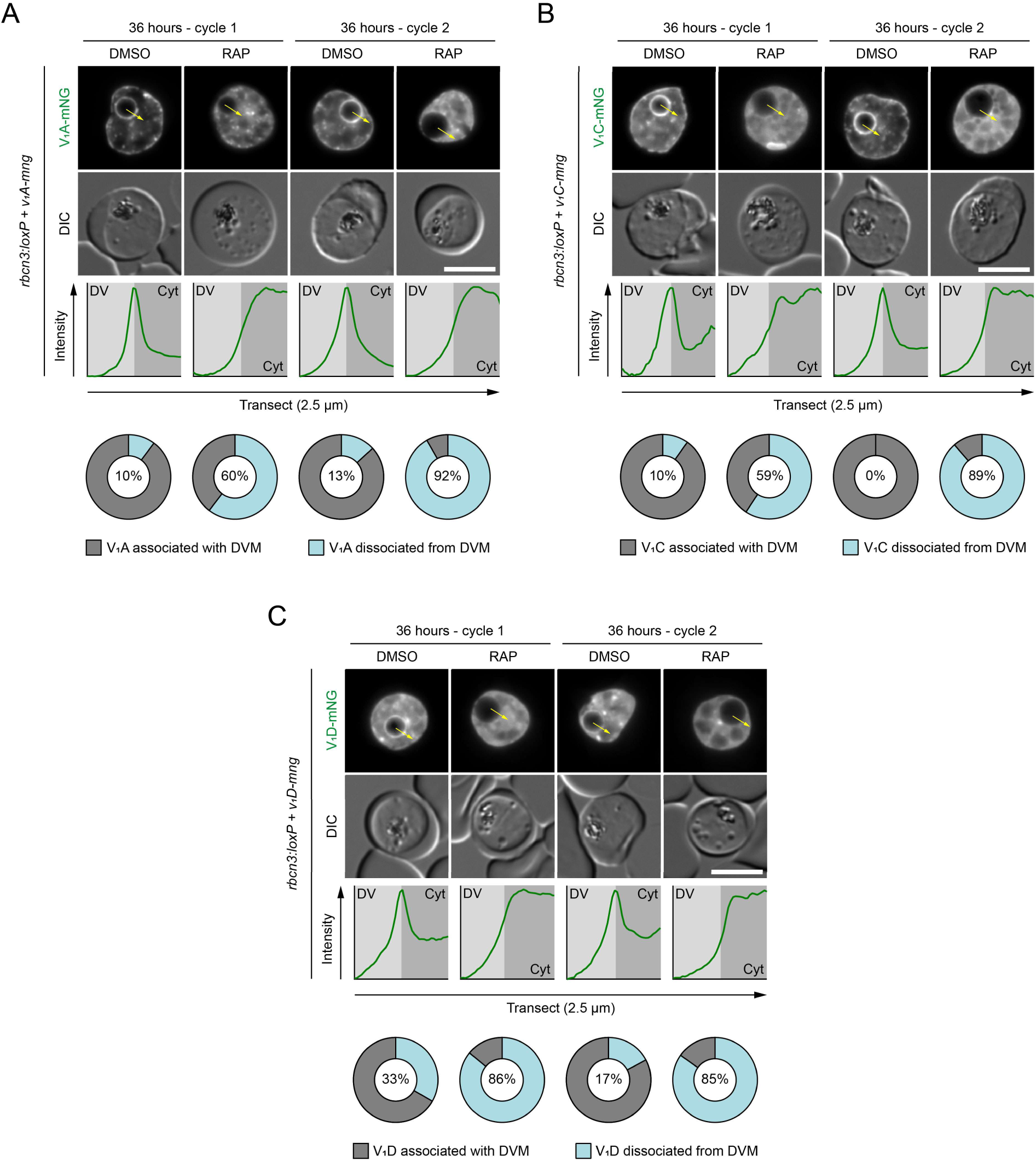
Rbcn3L inactivation induces dissociation of V-ATPase subunits across the V_1_ sector. **(A-C)** Fluorescence microscopy analysis of dimethyl sulfoxide (DMSO)- and rapamycin (RAP)-treated *rbcn3l:loxP* parasites expressing V_1_A (A), V_1_C (B), or V_1_D (C) endogenously tagged with mNeonGreen (mNG). Representative images from cycles 1 and 2, acquired at 36 hours post-invasion in each cycle, are shown. Yellow arrows indicate the transects used to plot fluorescence intensity profiles across the digestive vacuole (DV) lumen and parasite cytoplasm (Cyt). Pie charts show the proportions of parasites in which the respective V_1_ subunit remains associated with or dissociates from the digestive vacuole membrane (DVM). N (number of parasites analyzed, in the order shown in the pie charts) = (A) 196, 224, 116, and 188; (B) 61, 54, and 34; (C) 167, 129, 107, and 72. DIC, differential interference contrast. Scale bars, 5 µm.

**Supplementary Figure S4.**
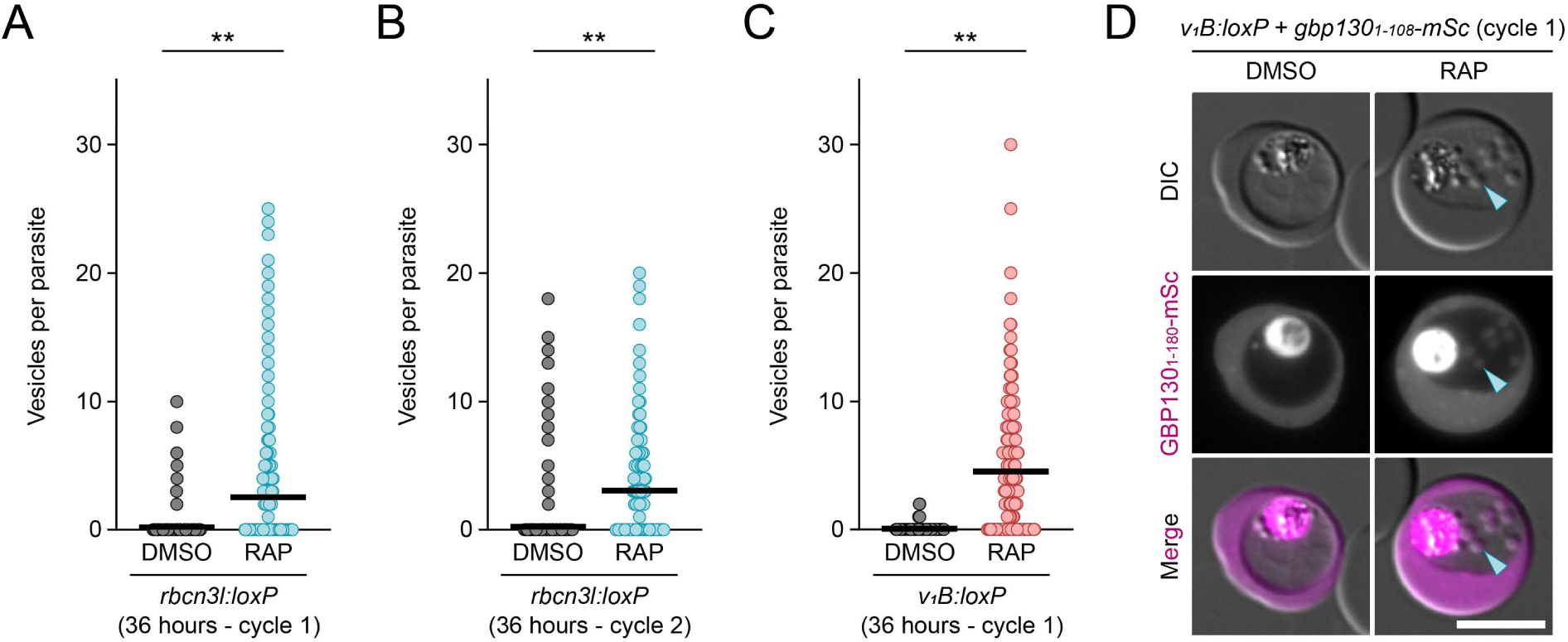
V-ATPase holoenzyme disruption causes accumulation of vesicles containing exported parasite proteins. **(A-C)** Quantification of vesicles visible by differential interference contrast (DIC) microscopy in dimethyl sulfoxide (DMSO)- and rapamycin (RAP)-treated *rbcn3l:loxP* (A,B) and *v_1_B:loxP* (C) parasites. All parasites were imaged at 36 hours post-invasion. *rbcn3l:loxP* parasites were imaged in cycles 1 and 2, whereas *v_1_B:loxP* parasites were imaged only in cycle 1. Individual and mean values are shown. **, *p* < 0.01; two-sided paired *t*-test. N = 1.379 (DMSO) and 1.737 (RAP) parasites from 16 biological replicates for (A); N = 1.205 (DMSO) and 1.261 (RAP) parasites from 16 biological replicates for (B); N = 239 (DMSO) and 291 (RAP) parasites from 5 biological replicates for (C). **(D)** Vesicles accumulating upon V_1_B inactivation contain exported parasite proteins. Shown are representative images of *v_1_B:loxP* parasites expressing mScarlet (mSc) fused to the export motif of glycophorin-binding protein 130 (GBP130). Blue arrowheads indicate accumulating vesicles positive for GBP130_1-108_-mSc. Scale bar, 5 µm.

**Supplementary Figure S5.**
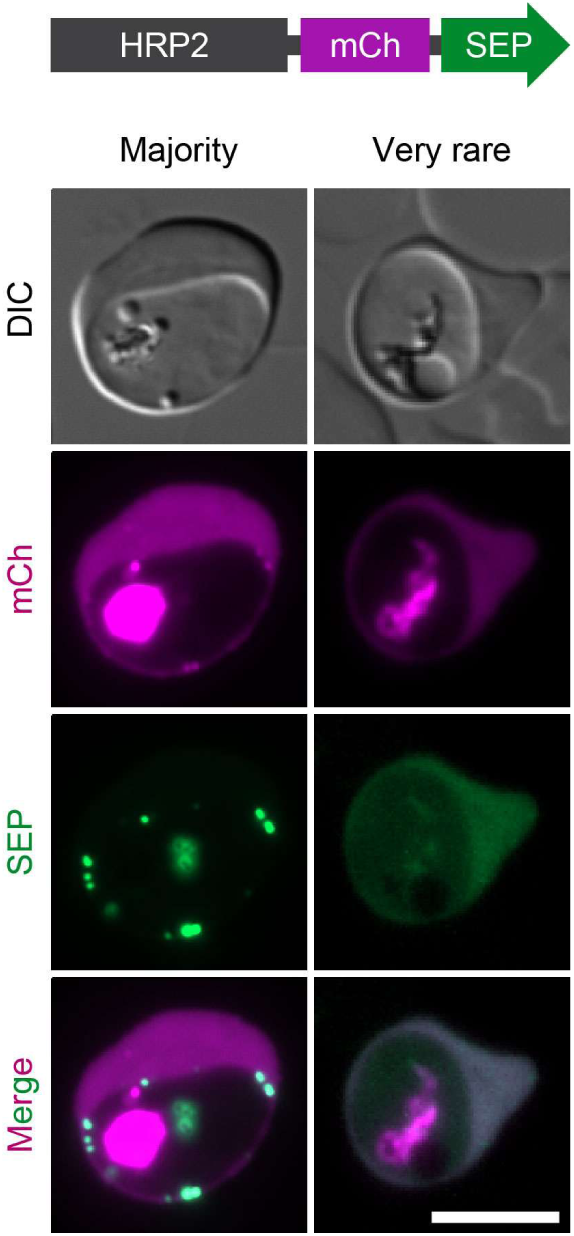
A dual-fluorescent pH biosensor shows limited export to the host cell cytosol. Histidine-rich protein 2 (HRP2) was C-terminally tagged with mCherry (mCh) and superecliptic pHluorin (SEP). Representative live fluorescence micrographs are shown. Most parasites exported mCh but retained SEP at the parasite periphery. Efficient export of both fluorescent proteins was observed only in rare instances. Scale bar, 5 µm.

**Supplementary Table S1.**
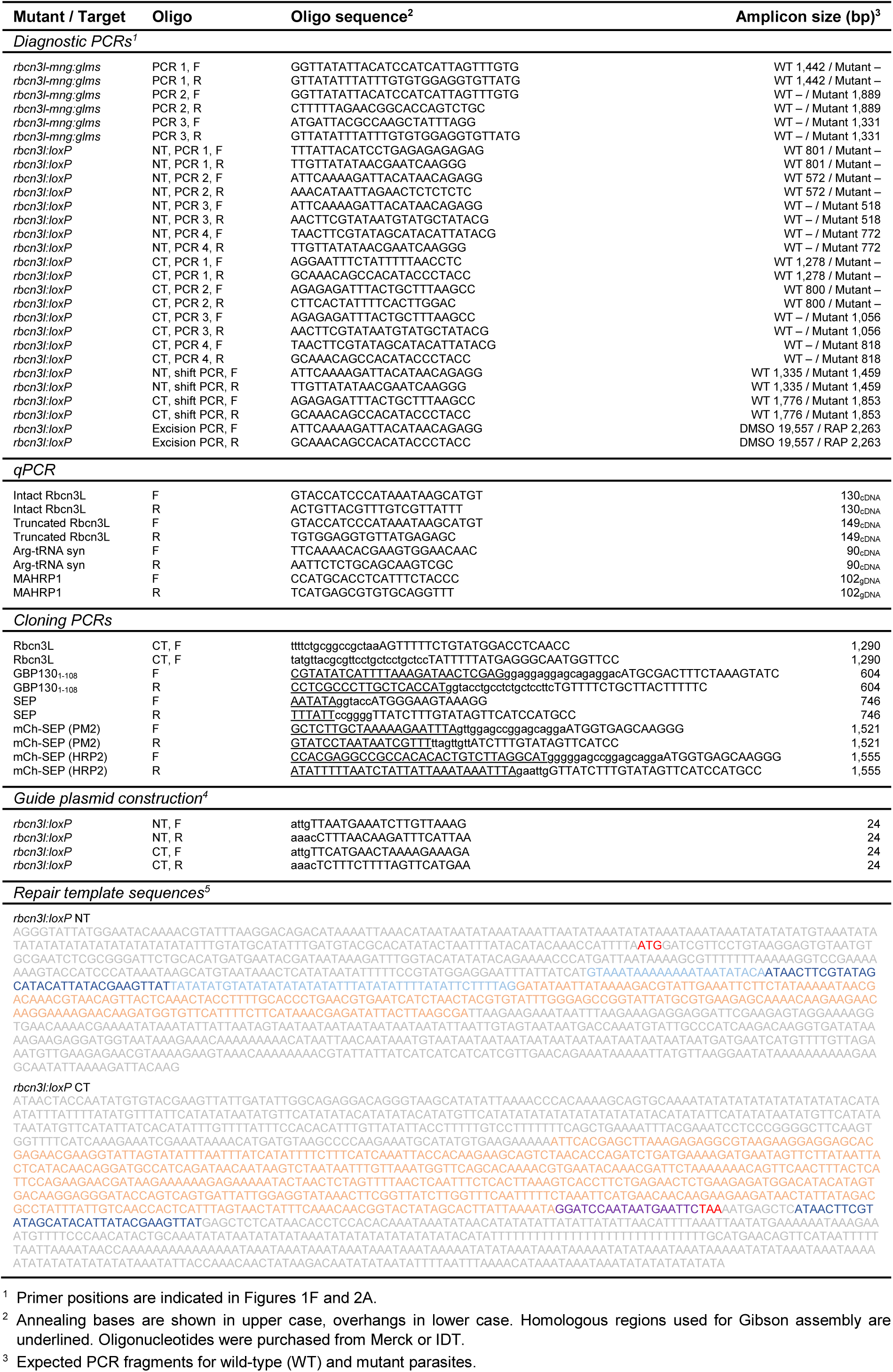
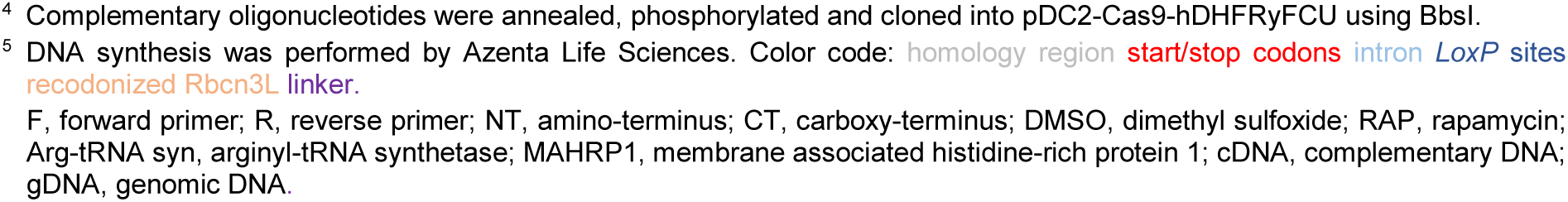
Oligonucleotides and repair templates used in this study.

**Supplementary Table S2.** Transgenic parasite lines used in this study.

| **Mutant** | **Parental strain<sup>1</sup>** | **Description<sup>2</sup>** |
|---|---|---|
| 3D7 | - | Wild-type |
| B11 | 3D7 | Constitutive expression of DiCre recombinase |
| *rbcn3l-mng:glms* | 3D7 | Endogenous mNG-tagging and conditional knockdown of Rbcn3L (SLI) |
| *rbcn3:loxP* | B11 (*61*) | Conditional deletion of Rbcn3L by DiCre (Cas9) |
| *rbcn3:loxP + pm2-mCh-sep* | *rbcn3:loxP* | Endogenous tagging of PM2 with mCh-SEP in Rbcn3L DiCre line (Cas9) |
| *rbcn3:loxP + hrp2-mCh-sep* | *rbcn3:loxP* | Endogenous tagging of HRP2 with mCh-SEP in Rbcn3L DiCre line (Cas9) |
| *rbcn3:loxP + v<sub>1</sub>A-mng* | *rbcn3:loxP* | Endogenous tagging of V<sub>1</sub>A with mNG in Rbcn3L DiCre line (Cas9) |
| *rbcn3:loxP + v<sub>1</sub>B-mng* | *rbcn3:loxP* | Endogenous tagging of V<sub>1</sub>B with mNG in Rbcn3L DiCre line (Cas9) |
| *rbcn3:loxP + v<sub>1</sub>C-mng* | *rbcn3:loxP* | Endogenous tagging of V<sub>1</sub>C with mNG in Rbcn3L DiCre line (Cas9) |
| *rbcn3:loxP + v<sub>1</sub>D-mng* | *rbcn3:loxP* | Endogenous tagging of V<sub>1</sub>D with mNG in Rbcn3L DiCre line (Cas9) |
| *rbcn3:loxP + v<sub>o</sub>a-mng* | *rbcn3:loxP* | Endogenous tagging of V<sub>o</sub>a with mNG in Rbcn3L DiCre line (Cas9) |
| *rbcn3:loxP + v<sub>o</sub>a-mng + mSc-rab5a* | *rbcn3:loxP + v<sub>o</sub>a-mng* | Expression of mSc-tagged Rab5A in Rbcn3L DiCre line with mNG-tagged V<sub>o</sub>a (episome) |
| *rbcn3:loxP + v<sub>o</sub>a-mng + mSc-rab6* | *rbcn3:loxP + v<sub>o</sub>a-mng* | Expression of mSc-tagged Rab6 in Rbcn3L DiCre line with mNG-tagged V<sub>o</sub>a (episome) |
| *rbcn3:loxP + v<sub>o</sub>a-mng + mSc-rab7* | *rbcn3:loxP + v<sub>o</sub>a-mng* | Expression of mSc-tagged Rab7 in Rbcn3L DiCre line with mNG-tagged V<sub>o</sub>a (episome) |
| *v<sub>1</sub>B:loxP* | B11 (*61*) | Conditional deletion of V<sub>1</sub>B by DiCre (Cas9) |
| *v<sub>1</sub>B:loxP + mSc-rab7* | *v<sub>1</sub>B:loxP (9)* | Expression of mSc-tagged Rab7 in V<sub>1</sub>B DiCre line (episome) |
| *v<sub>1</sub>B:loxP + gbp130<sub>1-108</sub>-mSc* | *v<sub>1</sub>B:loxP (9)* | Expression of exported mSc in V<sub>1</sub>B DiCre line (episome) |
| *v<sub>1</sub>B:loxP + gbp130<sub>1-108</sub>-mCh* | *v<sub>1</sub>B:loxP (9)* | Expression of exported mCh in V<sub>1</sub>B DiCre line (episome) |
| *v<sub>1</sub>B:loxP + gbp130<sub>1-108</sub>-sep* | *v<sub>1</sub>B:loxP (9)* | Expression of exported SEP in V<sub>1</sub>B DiCre line (episome) |

<sup>1</sup> Recipient strains used as genetic background for transfections.
<sup>2</sup> The genome-editing method is indicated in brackets. DiCre, dimerizable Cre recombinase; mNG, mNeonGreen; mCh, mCherry; SEP, superecliptic pHluorin; PM2, plasmepsin 2; GBP130, glycophorin-binding protein 130.

### Uncropped agarose gels

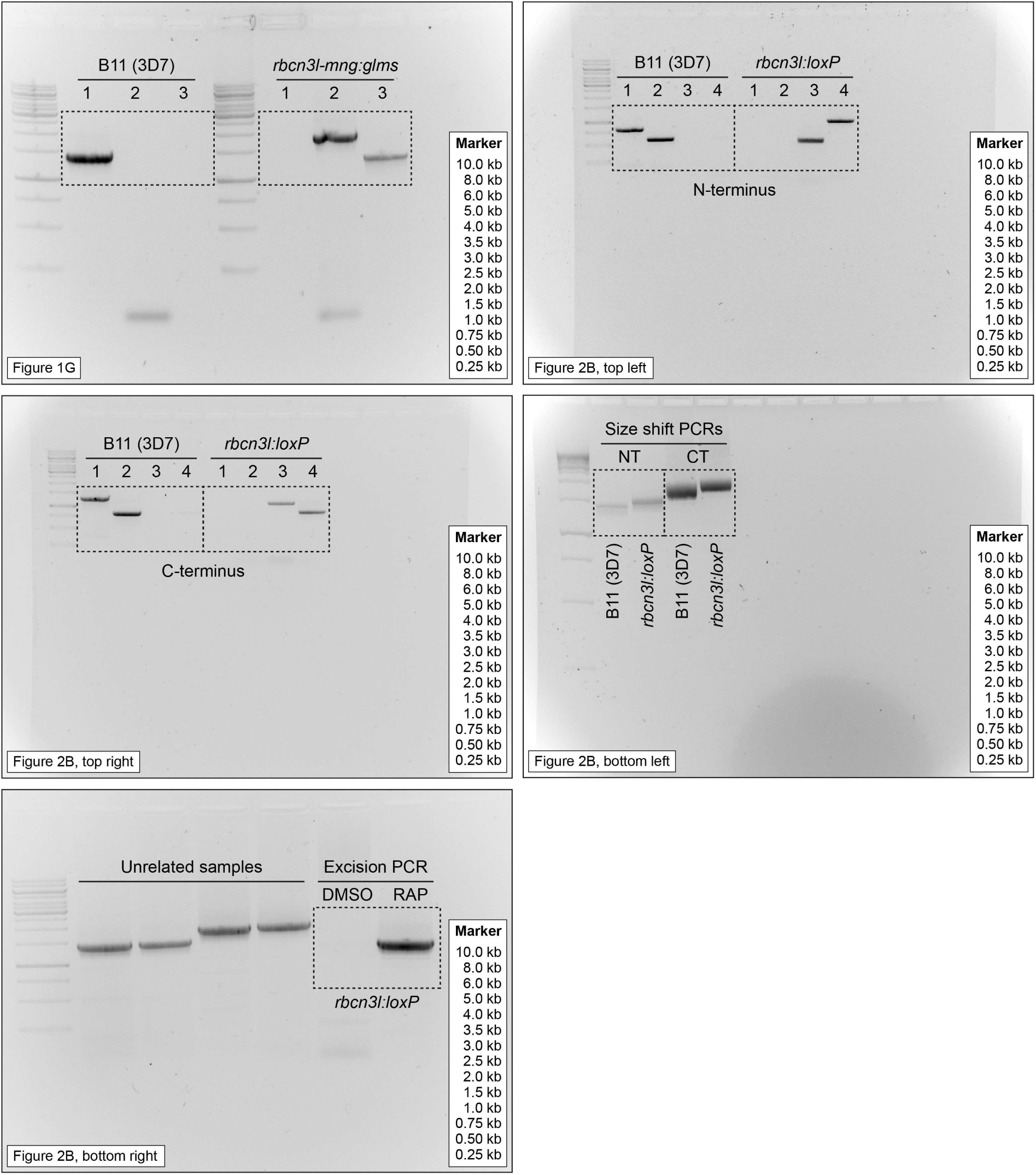

Shown are the full, unedited agarose gel images corresponding to the cropped images presented in Figures 1G and 2B. Dashed lines indicate the positions of the crops. Sample identities are labelled, and the sizes of the DNA marker bands are indicated.

## REFERENCES

1. J. M. Matz, J. R. Beck, M. J. Blackman, The parasitophorous vacuole of the blood-stage malaria parasite. Nat Rev Microbiol 18, 379–391 (2020).

2. M. E. Wickham, J. G. Culvenor, A. F. Cowman, Selective inhibition of a two-step egress of malaria parasites from the host erythrocyte. J Biol Chem 278, 37658–37663 (2003).

3. J. M. Matz, *Plasmodium*’s bottomless pit: properties and functions of the malaria parasite’s digestive vacuole. Trends Parasitol 38, 525–543 (2022).

4. S. G. Langreth, J. B. Jensen, R. T. Reese, W. Trager, Fine structure of human malaria in vitro. J Protozool 25, 443–452 (1978).

5. S. C. Xie, S. A. Ralph, L. Tilley, K13, the cytostome, and artemisinin resistance. Trends Parasitol 36, 533–544 (2020).

6. R. Sabitzki et al., Role of Rabenosyn-5 and Rab5b in host cell cytosol uptake reveals conservation of endosomal transport in malaria parasites. PLoS Biol 22, e3002639 (2024).

7. D. E. Goldberg, A. F. Slater, A. Cerami, G. B. Henderson, Hemoglobin degradation in the malaria parasite *Plasmodium falciparum*: an ordered process in a unique organelle. Proc Natl Acad Sci U S A 87, 2931–2935 (1990).

8. E. Jonscher et al., *Pf*VPS45 is required for host cell cytosol uptake by malaria blood stage parasites. Cell Host Microbe 25, 166–173 e165 (2019).

9. A. Alder et al., The role of *Plasmodium* V-ATPase in vacuolar physiology and antimalarial drug uptake. Proc Natl Acad Sci U S A 120, e2306420120 (2023).

10. K. J. Milani, T. G. Schneider, T. F. Taraschi, Defining the morphology and mechanism of the hemoglobin transport pathway in *Plasmodium falciparum*-infected erythrocytes. Eukaryot Cell 14, 415–426 (2015).

11. A. Yayon, H. Ginsburg, Chloroquine inhibits the degradation of endocytic vesicles in human malaria parasites. Cell Biol Int Rep 7, 895 (1983).

12. S. H. Shafik et al., The natural function of the malaria parasite’s chloroquine resistance transporter. Nat Commun 11, 3922 (2020).

13. G. S. Saggu et al., Identification of a large anion channel required for digestive vacuole acidification and amino acid export in *Plasmodium falciparum*. PLoS Biol 23, e3003202 (2025).

14. W. H. Brown, Malarial pigment (so-called melanin): Its nature and mode of production. J Exp Med 13, 290–299 (1911).

15. S. Pagola, P. W. Stephens, D. S. Bohle, A. D. Kosar, S. K. Madsen, The structure of malaria pigment beta-haematin. Nature 404, 307–310 (2000).

16. J. Liu, E. S. Istvan, I. Y. Gluzman, J. Gross, D. E. Goldberg, *Plasmodium falciparum* ensures its amino acid supply with multiple acquisition pathways and redundant proteolytic enzyme systems. Proc Natl Acad Sci U S A 103, 8840–8845 (2006).

17. A. U. Orjih, J. S. Ryerse, C. D. Fitch, Hemoglobin catabolism and the killing of intraerythrocytic *Plasmodium falciparum* by chloroquine. Experientia 50, 34–39 (1994).

18. K. N. Olafson, T. Q. Nguyen, J. D. Rimer, P. G. Vekilov, Antimalarials inhibit hematin crystallization by unique drug-surface site interactions. Proc Natl Acad Sci U S A 114, 7531–7536 (2017).

19. K. Bachhawat, C. J. Thomas, N. Surolia, A. Surolia, Interaction of chloroquine and its analogues with heme: An isothermal titration calorimetric study. Biochem Biophys Res Commun 276, 1075–1079 (2000).

20. S. R. Meshnick, A. Thomas, A. Ranz, C. M. Xu, H. Z. Pan, Artemisinin (qinghaosu): the role of intracellular hemin in its mechanism of antimalarial action. Mol Biochem Parasitol 49, 181–189 (1991).

21. F. Zhang, D. K. Gosser, Jr., S. R. Meshnick, Hemin-catalyzed decomposition of artemisinin (qinghaosu). Biochem Pharmacol 43, 1805–1809 (1992).

22. N. Klonis et al., Artemisinin activity against *Plasmodium falciparum* requires hemoglobin uptake and digestion. Proc Natl Acad Sci U S A 108, 11405–11410 (2011).

23. J. Birnbaum et al., A Kelch13-defined endocytosis pathway mediates artemisinin resistance in malaria parasites. Science 367, 51–59 (2020).

24. J. W. Lin et al., Replication of *Plasmodium* in reticulocytes can occur without hemozoin formation, resulting in chloroquine resistance. J Exp Med 212, 893–903 (2015).

25. Y. Kuhn, P. Rohrbach, M. Lanzer, Quantitative pH measurements in *Plasmodium falciparum*-infected erythrocytes using pHluorin. Cell Microbiol 9, 1004–1013 (2007).

26. R. Banerjee et al., Four plasmepsins are active in the *Plasmodium falciparum* food vacuole, including a protease with an active-site histidine. Proc Natl Acad Sci U S A 99, 990–995 (2002).

27. T. J. Egan, W. W. Mavuso, K. K. Ncokazi, The mechanism of beta-hematin formation in acetate solution. Parallels between hemozoin formation and biomineralization processes. Biochemistry 40, 204–213 (2001).

28. K. J. Saliba et al., Acidification of the malaria parasite’s digestive vacuole by a H^+^-ATPase and a H^+^-pyrophosphatase. J Biol Chem 278, 5605–5612 (2003).

29. P. S. Hameed et al., Triaminopyrimidine is a fast-killing and long-acting antimalarial clinical candidate. Nat Commun 6, 6715 (2015).

30. J. Reader et al., Multistage and transmission-blocking targeted antimalarials discovered from the open-source MMV Pandemic Response Box. Nat Commun 12, 269 (2021).

31. C. A. Homewood, D. C. Warhurst, W. Peters, V. C. Baggaley, Lysosomes, pH and the anti-malarial action of chloroquine. Nature 235, 50–52 (1972).

32. Y. B. Hu, E. B. Dammer, R. J. Ren, G. Wang, The endosomal-lysosomal system: from acidification and cargo sorting to neurodegeneration. Transl Neurodegener 4, 18 (2015).

33. S. A. Freeman, S. Grinstein, J. Orlowski, Determinants, maintenance, and function of organellar pH. Physiol Rev 103, 515–606 (2023).

34. V. Marshansky, J. L. Rubinstein, G. Gruber, Eukaryotic V-ATPase: novel structural findings and functional insights. Biochim Biophys Acta 1837, 857–879 (2014).

35. M. P. Collins, M. Forgac, Regulation and function of V-ATPases in physiology and disease. Biochim Biophys Acta Biomembr 1862, 183341 (2020).

36. J. Zhao, S. Benlekbir, J. L. Rubinstein, Electron cryomicroscopy observation of rotational states in a eukaryotic V-ATPase. Nature 521, 241–245 (2015).

37. M. Nakanishi-Matsui, M. Sekiya, R. K. Nakamoto, M. Futai, The mechanism of rotating proton pumping ATPases. Biochim Biophys Acta 1797, 1343–1352 (2010).

38. J. J. Tomashek, B. S. Garrison, D. J. Klionsky, Reconstitution in vitro of the V1 complex from the yeast vacuolar proton-translocating ATPase. Assembly recapitulates mechanism. J Biol Chem 272, 16618–16623 (1997).

39. J. J. Tomashek, J. L. Sonnenburg, J. M. Artimovich, D. J. Klionsky, Resolution of subunit interactions and cytoplasmic subcomplexes of the yeast vacuolar proton-translocating ATPase. J Biol Chem 271, 10397–10404 (1996).

40. L. A. Graham, K. J. Hill, T. H. Stevens, Assembly of the yeast vacuolar H^+^-ATPase occurs in the endoplasmic reticulum and requires a Vma12p/Vma22p assembly complex. J Cell Biol 142, 39–49 (1998).

41. K. J. Hill, T. H. Stevens, Vma21p is a yeast membrane protein retained in the endoplasmic reticulum by a di-lysine motif and is required for the assembly of the vacuolar H(+)-ATPase complex. Mol Biol Cell 5, 1039–1050 (1994).

42. K. J. Parra, P. M. Kane, Reversible association between the V1 and V0 domains of yeast vacuolar H^+^-ATPase is an unconventional glucose-induced effect. Mol Cell Biol 18, 7064–7074 (1998).

43. P. M. Kane, Disassembly and reassembly of the yeast vacuolar H(+)-ATPase in vivo. J Biol Chem 270, 17025–17032 (1995).

44. R. A. Oot, P. M. Kane, E. A. Berry, S. Wilkens, Crystal structure of yeast V1-ATPase in the autoinhibited state. EMBO J 35, 1694–1706 (2016).

45. N. J. Stam, S. Wilkens, Structure of the lipid nanodisc-reconstituted vacuolar ATPase proton channel: Definition of the interaction of rotor and stator and implications for enzyme regulation by reversible dissociation. J Biol Chem 292, 1749–1761 (2017).

46. M. C. Jaskolka, S. R. Winkley, P. M. Kane, RAVE and Rabconnectin-3 complexes as signal dependent regulators of organelle acidification. Front Cell Dev Biol 9, 698190 (2021).

47. A. M. Smardon, N. D. Nasab, M. Tarsio, T. T. Diakov, P. M. Kane, Molecular interactions and cellular itinerary of the yeast rave (regulator of the H^+^-ATPase of vacuolar and endosomal membranes) complex. J Biol Chem 290, 27511–27523 (2015).

48. H. Wang, M. Tarsio, P. M. Kane, J. L. Rubinstein, Structure of yeast RAVE bound to a partial V(1) complex. Proc Natl Acad Sci U S A 121, e2414511121 (2024).

49. A. M. Smardon, M. Tarsio, P. M. Kane, The RAVE complex is essential for stable assembly of the yeast V-ATPase. J Biol Chem 277, 13831–13839 (2002).

50. S. R. Winkley, P. M. Kane, The ROGDI protein mutated in Kohlschutter-Tonz syndrome is a novel subunit of the Rabconnectin-3 complex implicated in V-ATPase assembly. J Biol Chem 301, 108381 (2025).

51. N. Shadija, S. Dass, W. Xu, L. Wang, H. Ke, Functionality of the V-type ATPase during asexual growth and development of *Plasmodium falciparum*. J Biol Chem 300, 107608 (2024).

52. Y. Schmitz et al., *Pf*ATG18 links V-ATPase assembly to endocytic membrane dynamics in malaria parasites. PLoS Pathog 22, e1014608 (2026).

53. J. H. Seol, A. Shevchenko, A. Shevchenko, R. J. Deshaies, Skp1 forms multiple protein complexes, including RAVE, a regulator of V-ATPase assembly. Nat Cell Biol 3, 384–391 (2001).

54. R. Rashpa, N. Klages, D. Schvartz, C. Pasquarello, M. Brochet, The Skp1-Cullin1-FBXO1 complex is a pleiotropic regulator required for the formation of gametes and motile forms in *Plasmodium berghei*. Nat Commun 14, 1312 (2023).

55. H. Mi, A. Muruganujan, J. T. Casagrande, P. D. Thomas, Large-scale gene function analysis with the PANTHER classification system. Nat Protoc 8, 1551–1566 (2013).

56. J. Abramson et al., Accurate structure prediction of biomolecular interactions with AlphaFold 3. Nature 630, 493–500 (2024).

57. M. Kucharski et al., A comprehensive RNA handling and transcriptomics guide for high-throughput processing of *Plasmodium* blood-stage samples. Malar J 19, 363 (2020).

58. J. Birnbaum et al., A genetic system to study *Plasmodium falciparum* protein function. Nat Methods 14, 450–456 (2017).

59. M. Breker, M. Gymrek, M. Schuldiner, A novel single-cell screening platform reveals proteome plasticity during yeast stress responses. J Cell Biol 200, 839–850 (2013).

60. E. Knuepfer, M. Napiorkowska, C. van Ooij, A. A. Holder, Generating conditional gene knockouts in *Plasmodium* - a toolkit to produce stable DiCre recombinase-expressing parasite lines using CRISPR/Cas9. Sci Rep 7, 3881 (2017).

61. A. J. Perrin et al., The actinomyosin motor drives malaria parasite red blood cell invasion but not egress. mBio 9, e00905–00918 (2018).

62. M. Koivusalo et al., Amiloride inhibits macropinocytosis by lowering submembranous pH and preventing Rac1 and Cdc42 signaling. J Cell Biol 188, 547–563 (2010).

63. D. B. Sacks et al., Guidelines and recommendations for laboratory analysis in the diagnosis and management of diabetes mellitus. Diabetes Care 46, e151–e199 (2023).

64. P. A. Sigala, J. R. Crowley, J. P. Henderson, D. E. Goldberg, Deconvoluting heme biosynthesis to target blood-stage malaria parasites. Elife 4, e09143 (2015).

65. J. P. Mesen-Ramirez et al., HOPS/CORVET tethering complexes are critical for endocytosis and protein trafficking to invasion related organelles in malaria parasites. PLoS Pathog 21, e1013053 (2025).

66. M. J. Bayer, C. Reese, S. Buhler, C. Peters, A. Mayer, Vacuole membrane fusion: V0 functions after trans-SNARE pairing and is coupled to the Ca^2+^-releasing channel. J Cell Biol 162, 211–222 (2003).

67. A. Mukherjee et al., A phosphoinositide-binding protein acts in the trafficking pathway of hemoglobin in the malaria parasite *Plasmodium falciparum*. mBio 13, e0323921 (2022).

68. M. D. Lazarus, T. G. Schneider, T. F. Taraschi, A new model for hemoglobin ingestion and transport by the human malaria parasite *Plasmodium falciparum*. J Cell Sci 121, 1937–1949 (2008).

69. W. A. Smythe, K. A. Joiner, H. C. Hoppe, Actin is required for endocytic trafficking in the malaria parasite *Plasmodium falciparum*. Cell Microbiol 10, 452–464 (2008).

70. R. J. Howard et al., Secretion of a malarial histidine-rich protein (*Pf*HRPII) from *Plasmodium falciparum*-infected erythrocytes. J Cell Biol 103, 1269–1277 (1986).

71. S. Roucheray, M. R. Narciso, D. Richard, Characterization of the malaria parasite *Plasmodium falciparum* Tepsin homolog. Microbiol Spectr 13, e0328824 (2025).

72. J. Van Wye et al., Identification and localization of rab6, separation of rab6 from ERD2 and implications for an ‘unstacked’ Golgi, in *Plasmodium falciparum*. Mol Biochem Parasitol 83, 107–120 (1996).

73. G. B. Farias, et al., *Pf*Rab5a defines a divergent trafficking pathway required for apical organelle biogenesis in *Plasmodium falciparum*. Res Sq (Preprint), (2026).

74. S. R. Mack, S. Samuels, J. P. Vanderberg, Hemolymph of *Anopheles stephensi* from noninfected and *Plasmodium berghei*-infected mosquitoes. 3. Carbohydrates. J Parasitol 65, 217–221 (1979).

75. E. Shao, M. Forgac, Involvement of the nonhomologous region of subunit A of the yeast V-ATPase in coupling and in vivo dissociation. J Biol Chem 279, 48663–48670 (2004).

76. Z. P. Feng et al., Abundance of intrinsically unstructured proteins in *P. falciparum* and other apicomplexan parasite proteomes. Mol Biochem Parasitol 150, 256–267 (2006).

77. R. Sudhakar, D. Das, S. Thanumalayan, S. Gorde, P. S. Sijwali, *Plasmodium falciparum* Atg18 localizes to the food vacuole via interaction with the multi-drug resistance protein 1 and phosphatidylinositol 3-phosphate. Biochem J 478, 1705–1732 (2021).

78. P. Agrawal, R. Manjithaya, N. Surolia, Autophagy-related protein *Pf*ATG18 participates in food vacuole dynamics and autophagy-like pathway in *Plasmodium falciparum*. Mol Microbiol 113, 766–782 (2020).

79. Z. Rizvi et al., *Plasmodium falciparum* contains functional SCF and CRL4 ubiquitin E3 ligases, and CRL4 is critical for cell division and membrane integrity. PLoS Pathog 20, e1012045 (2024).

80. D. Marapana et al., Functional characterisation of components in two *Plasmodium falciparum* Cullin-RING-Ligase complexes. Sci Rep 15, 21359 (2025).

81. E. J. Brace, L. P. Parkinson, R. S. Fuller, Skp1p regulates Soi3p/Rav1p association with endosomal membranes but is not required for vacuolar ATPase assembly. Eukaryot Cell 5, 2104–2113 (2006).

82. N. Klonis et al., Evaluation of pH during cytostomal endocytosis and vacuolar catabolism of haemoglobin in *Plasmodium falciparum*. Biochem J 407, 343–354 (2007).

83. E. Khosrowabadi, S. Kellokumpu, Golgi pH and ion homeostasis in health and disease. Rev Physiol Biochem Pharmacol 185, 1–23 (2023).

84. Y. Moriyama, N. Nelson, H^+^-translocating ATPase in Golgi apparatus. Characterization as vacuolar H^+^-ATPase and its subunit structures. J Biol Chem 264, 18445–18450 (1989).

85. N. S. Struck et al., Spatial dissection of the cis- and trans-Golgi compartments in the malaria parasite *Plasmodium falciparum*. Mol Microbiol 67, 1320–1330 (2008).

86. J. Cubillán-Marín et al., Vesicle adaptors in malaria parasites show conservation and flexibility of protein sorting machinery. J Cell Biol 224, e202504062 (2025).

87. S. Kawasaki-Nishi, T. Nishi, M. Forgac, Yeast V-ATPase complexes containing different isoforms of the 100-kDa a-subunit differ in coupling efficiency and in vivo dissociation. J Biol Chem 276, 17941–17948 (2001).

88. M. F. Manolson et al., STV1 gene encodes functional homologue of 95-kDa yeast vacuolar H(+)-ATPase subunit Vph1p. J Biol Chem 269, 14064–14074 (1994).

89. A. M. Smardon et al., The RAVE complex is an isoform-specific V-ATPase assembly factor in yeast. Mol Biol Cell 25, 356–367 (2014).

90. J. Rink, E. Ghigo, Y. Kalaidzidis, M. Zerial, Rab conversion as a mechanism of progression from early to late endosomes. Cell 122, 735–749 (2005).

91. A. Wandinger-Ness, M. Zerial, Rab proteins and the compartmentalization of the endosomal system. Cold Spring Harb Perspect Biol 6, a022616 (2014).

92. A. Bourgeois et al., The malaria parasite *Plasmodium falciparum* Vps15 is a Phosphatidylinositol 3-kinase interactor important for host-cell cytosol delivery to the food vacuole and apicoplast and mitochondrion dynamics. PLoS Pathog 22, e1014526 (2026).

93. J. A. Thomas et al., Development and application of a simple plaque assay for the human malaria parasite *Plasmodium falciparum*. PLoS One 11, e0157873 (2016).

94. E. Pietsch et al., Disruption of a *Plasmodium falciparum* patatin-like phospholipase delays male gametocyte exflagellation. Mol Microbiol 121, 529–542 (2024).

95. E. Pietsch et al., A patatin-like phospholipase is important for mitochondrial function in malaria parasites. mBio 14, e0171823 (2023).

96. A. Alder et al., A non-reactive natural product precursor of the duocarmycin family has potent and selective antimalarial activity. Cell Chem Biol 29, 840–853 (2021).

97. I. Letunic, P. Bork, SMART v10: three decades of the protein domain annotation resource. Nucleic Acids Res 54, D499–D503 (2026).

